# Prediction of DNA-binding specificity from transcription factor sequences

**DOI:** 10.64898/2026.12.05.771562

**Authors:** Junchen Luo, Yunzhi Lang, Zhi Wang, Xiaoliang Sunney Xie, Mingchen Chen

## Abstract

Sequence-specific transcription factors (TFs) recognize cis-regulatory DNA through characteristic binding motifs, yet experimentally determined profiles remain unavailable for a vast portion of the TF repertoire. Here, we introduce Seq2PWM, an end-to-end deep-learning framework that predicts position weight matrices (PWMs) directly from TF DNA-binding domain sequences, completely bypassing the need for resolved protein–DNA complex structures. By translating pretrained protein language-model representations directly into nucleotide preferences, Seq2PWM successfully accommodates both individual TFs and heterodimeric complexes. Through rigorous homology-controlled evaluations, Seq2PWM accurately reconstructed experimental motifs, significantly outperforming homology-based motif transfer and the structure-based DeepPBS model. Furthermore, model-derived attention scores reliably localized to physical protein–DNA interfaces, providing structural and biophysical insight without requiring geometric inputs. These results demonstrate that protein sequence alone can drive highly scalable TF motif prediction, structural residue prioritization, and the comparative analysis of DNA-recognition specificities across evolutionary lineages.

## Introduction

Sequence-specific transcription factors (TFs) regulate gene expression by recognizing short DNA motifs within cis-regulatory elements, including promoters and enhancers [1]. Their DNA-binding preferences are commonly represented as position frequency matrices (PFMs) or normalized position probability matrices (PPMs), which can be converted into position weight matrices (PWMs) for sequence scoring [2]. These motif representations are widely used to predict candidate TF-binding sites and assess motif enrichment in regulatory regions [3], as well as to prioritize noncoding variants that may alter TF binding [4]. However, experimentally supported motif coverage remains incomplete. The human genome contains more than 1,600 likely sequence-specific TFs [1], whereas databases like JASPAR [5] and HOCOMOCO [6] currently provide binding models for only about 1,000 human TFs. Coverage is likely to be even sparser for poorly characterized DNA-binding-domain families and non-model species, limiting cross-species regulatory analyses that require TF-specific binding models [5, 7].

High-throughput assays, such as Protein-Binding Microarrays (PBMs) [8], High-Throughput Systematic Evolution of Ligands by EXponential enrichment (HT-SELEX) [9–11], and Chromatin Immuno-Precipitation (ChIP-seq) [12], have substantially expanded our knowledge of TF specificities, but they are difficult to apply systematically to every TF. *In vitro* measurements require recombinant protein constructs and can be sensitive to experimental conditions [2, 13], whereas *in vivo* profiles are dependent on cellular context, chromatin accessibility, and the availability of suitable antibodies [7]. Furthermore, mapping the composite specificity of TF pairs remains a major challenge, as it depends on partner identity, orientation, and DNA-mediated cooperativity, rather than simply reflecting the concatenation of two monomer motifs [14, 15].

Computational inference offers a scalable alternative, typically by transferring the motif of a characterized TF to a homolog with a similar DNA-binding domain (DBD) [7]. However, this strategy becomes unreliable as sequences diverge or specificity-determining residues change [16]. Previous sequence-based machine-learning approaches often depend on engineered features, family-specific alignments, or predefined structural mappings [17–21]. Conversely, structure-based models such as DeepPBS [22] predict DNA-binding specificity across protein families but require an experimentally determined or accurately modeled protein–DNA complex. Protein language models provide transferable residue-level representations that can support prediction across diverse protein families [23]. More recently, Seq2K_d_ combined protein-language-model representations with DNA-sequence inputs to predict TF–DNA binding affinity and derived *de novo* motifs from predicted high-affinity genomic sites [24]. Nevertheless, direct end-to-end generation of a motif matrix from TF sequence alone, without first scoring a large collection of candidate DNA sequences, remains comparatively underexplored.

Here, we present Seq2PWM, an end-to-end framework that predicts DNA-binding specificity directly from TF DBD sequences. By combining pretrained protein language-model representations with local sequence encoding and cross-attention, Seq2PWM directly generates a nucleotide-probability matrix from either an individual TF or a TF pair, without requiring a protein–DNA structure as input. We evaluate the model using cluster-wise homology-controlled cross-validation, an independent plant TF collection, and the DeepPBS structure benchmark. We further test whether model-derived residue-importance scores are enriched near physical protein–DNA interfaces and whether joint encoding of paired DBD sequences improves TF-pair composite-motif prediction.

## Results

### Seq2PWM learns a direct sequence-to-motif representation

To establish a robust sequence-to-motif mapping, we curated a comprehensive dataset of 5,619 high-quality TF–PWM pairs, representing 2,680 unique transcription factors with annotated DNA-binding domains (DBDs) (Fig. 1B). This dataset was augmented with curated negative sequences to train the model to discriminate annotated DBDs from non-binding regions (Fig. S1). For heterodimeric complexes, we similarly assembled a dedicated dataset of paired DBD sequences and their composite motifs (Fig. 1B).

**Figure 1:**
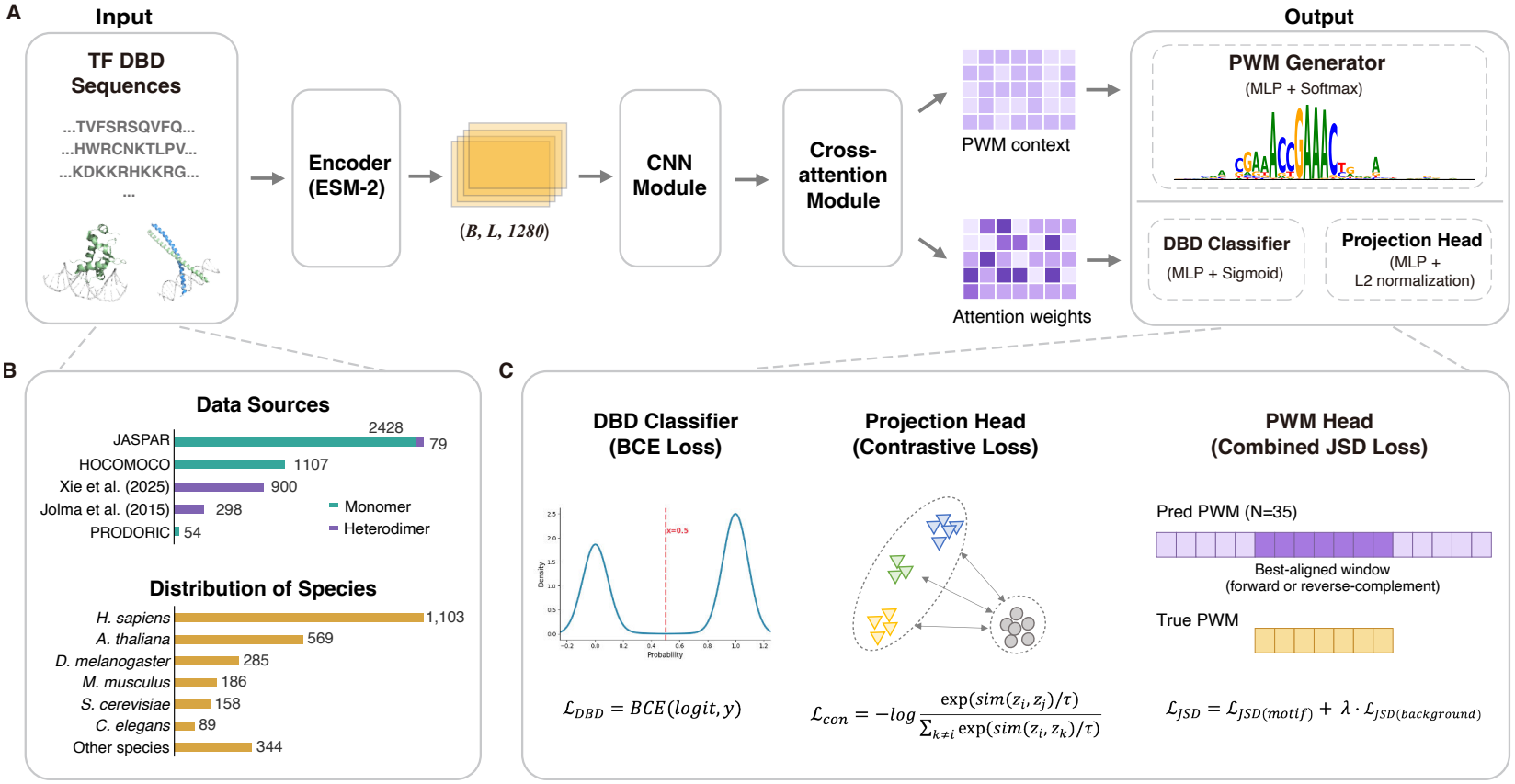
Overview of the Seq2PWM architecture, training data, and learning objectives. **A**, Seq2PWM encodes TF DNA-binding domain (DBD) sequences using pretrained ESM-2 residue embeddings, followed by a convolutional layer and multi-head cross-attention. The resulting representation is used to generate a fixed-length nucleotide-probability matrix, classify DBD sequences, and derive residue-level importance scores from the attention weights. **B,** Summary of the curated data, showing the number of transcription factors obtained from each source for the monomer and heterodimer subsets, together with the species distribution of the monomer records. **C,** The multi-task learning framework. Seq2PWM is co-optimized using a combined PWM reconstruction loss, binary cross-entropy for DBD classification, and a contrastive loss for robust representation learning.

Seq2PWM translates protein sequence directly into a corresponding DNA-binding preference using a multi-task architecture (Fig. 1A). Each input sequence is represented by residue-level embeddings from the pretrained ESM-2 protein language model [23], and processed by a one-dimensional convolutional encoder to capture local sequence features. A multi-head cross-attention module then aggregates the encoded protein representation into 35 learnable output positions, which are decoded into a fixed 35-position nucleotide-probability matrix. During training, the experimentally annotated motif is matched to the best-aligned window in either the forward or reverse-complement orientation, while positions outside the aligned window are regularized toward a uniform nucleotide background. This common output space accommodates motifs of different annotated lengths and typically yields a localized high-information region surrounded by low-information positions.

For TF pairs, Seq2PWM jointly encodes both DBD sequences while using chain-identity embeddings to preserve the identity of each interaction partner, allowing sequence features from both subunits to contribute to the predicted composite motif. The PWM-prediction objective is co-optimized with an auxiliary DBD-classification objective and a contrastive representation-learning objective (Fig. 1C). Together, these losses encourage the shared protein representation to capture both DNA-binding competence and nucleotide-level specificity, thereby supporting motif prediction and generalization across diverse TF sequences. The distribution of learned representations across TF families and negative sequences is visualized in Fig. S11.

### Seq2PWM accurately predicts monomer TF specificity and prioritizes DNA-proximal residues

We evaluated monomer TF specificity using cluster-wise 10-fold cross-validation to reduce homology leakage between training and test partitions (Fig. S2A). Aggregating predictions across the ten held-out folds, Seq2PWM reconstructed the experimental motifs with a median Jensen–Shannon divergence (JSD) of 0.059 and a mean JSD of 0.079. Overall, 66.46% of predictions had JSD below 0.10 and 85.37% had JSD below 0.15 (Fig. 2A). This metric uses the experimental motif length and reports the minimum over valid positions, forward/reverse-complement orientations, and retained reference motifs. It therefore measures recovery of at least one annotated binding mode rather than complete recovery of all alternative modes. Representative examples spanning the observed JSD range are shown in Fig. 2A. Prediction accuracy was broadly consistent across major DBD families (Fig. 2B). Most families had median JSD values below 0.10, whereas modular C2H2 zinc-finger TFs exhibited higher median JSD values. This lower performance may reflect the incomplete modularity and context-dependent nature of DNA recognition by C2H2 zinc-finger arrays, in which specificity can be influenced by neighboring fingers and residues outside the canonical specificity positions [25]. In addition, some C2H2 proteins use separate subsets of fingers to recognize distinct motifs, as demonstrated for Zfp335 [26], potentially complicating the mapping of a multi-finger sequence to a single reference PWM.

**Figure 2:**
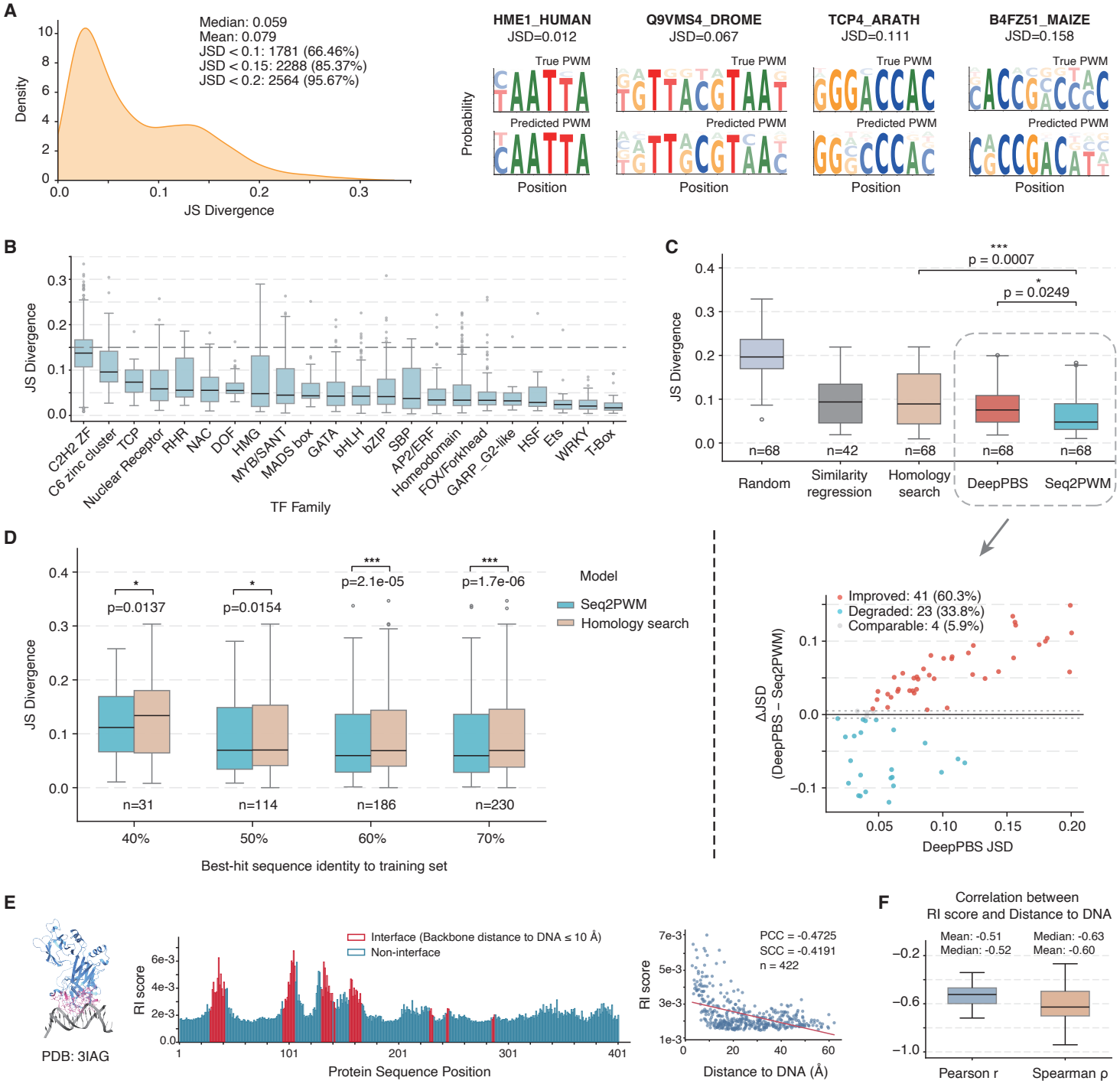
PWM prediction performance and residue-level DNA-recognition features learned by Seq2PWM. **A**, Overall prediction performance (Jensen-Shannon divergence, JSD) across the homology-controlled cross-validation dataset, alongside representative predicted PWMs compared to their experimental ground truths spanning a range of JSD values. Lower JSD indicates closer agreement between predicted and experimental PWMs. **B,** Prediction performance stratified across major transcription factor DNA-binding domain (DBD) families. **C,** Top, comparison of JSD for random motif assignment, similarity regression (SR), homology-based motif transfer, DeepPBS using the combined shape-and-groove (“both readouts”) mode, and Seq2PWM on the non-redundant DeepPBS benchmark. Random, homology-based transfer, DeepPBS, and Seq2PWM were evaluated on all 68 benchmark sequence entries; SR was applicable to 42 entries because the published SR models are family specific. The shown *P* values are one-sided paired Wilcoxon signed-rank tests comparing Seq2PWM with homology-based transfer and DeepPBS at the sequence-entry level. Bottom, relationship between DeepPBS prediction error and the performance gain of Seq2PWM. Red points with positive values on the y-axis indicate cases in which Seq2PWM achieved lower prediction error than DeepPBS. **D,** Independent plant evaluation. The complete collection comprised 259 experimentally annotated TFs, and the analysis of all 259 proteins without conditioning on the model’s auxiliary classification output is provided in Fig. S5E. The panel shows the corresponding comparison of Seq2PWM and homology-based motif transfer for the 230 of 259 proteins predicted to be DBD-positive by Seq2PWM. **E,** Model-derived residue-importance (RI) scores for the SUH–DNA complex (PDB: 3IAG). DNA-proximal interface residues tend to receive higher RI scores in this example. **F,** Systematic negative correlation between RI scores and physical distance to DNA across the broader protein–DNA structural benchmark, underscoring the biophysical relevance of the learned attention weights.

We next compared Seq2PWM with random motif assignment, homology-based motif transfer, similarity regression (SR) [17], and the structure-based DeepPBS model on the original DeepPBS benchmark of 68 non-redundant protein sequences [22]. For this comparison, every training cluster containing a benchmark protein was removed at the 70% sequence-identity threshold (Fig. S4A). Published SR models are family specific, and an applicable SR model was available for only 42 of the 68 benchmark sequences. Seq2PWM achieved significantly lower JSD than both homology-based transfer (one-sided paired Wilcoxon signed-rank test, *P* = 0.0007) and DeepPBS (*P* = 0.0249; Fig. 2C). Relative to DeepPBS, Seq2PWM achieved lower JSD for 41 of 68 proteins (60.3%), higher JSD for 23 proteins (33.8%), and comparable performance for 4 proteins (5.9%). Lowering the sequence-identity threshold used to exclude homologous training proteins from 70% to 40% progressively increased Seq2PWM error, but predictive signal remained detectable at the most stringent cutoff (Fig. S4B, C). On the matched subset of 42 benchmark proteins supported by SR, Seq2PWM achieved lower JSD for 30 proteins (71.4%) (Fig. S4D).

We further evaluated generalization using an independently curated collection of 259 plant TFs from EEADannot [27], retained after homology filtering against the training resource (Fig. S5). Fig. 2D shows the 230 of 259 proteins (88.8%) that Seq2PWM classified as DBD-positive, allowing performance to be examined among predictions accepted by the auxiliary classifier. To avoid conditioning the independent evaluation solely on the model’s own classification output, the complete analysis of all 259 experimentally annotated plant TFs is reported in Fig. S5E. The full set showed the same overall direction of effect, with Seq2PWM outperforming homology-based motif transfer at the 50%, 60%, and 70% best-hit sequence-identity cutoffs; the smallest *<* 40% subset (*n* = 47) did not reach statistical significance. Consistently, the paired-difference analyses showed improved predictions for 116 of the 230 DBD-positive TFs (50.4%; Fig. S5D) and for 128 of all 259 TFs (49.4%; Fig. S5F). The modestly higher fraction of improved predictions in the DBD-positive subset supports our interpretation that PWM predictions are more reliable for sequences identified by the model as DBD-positive.

Ablation analyses further supported contributions from both the architecture and the auxiliary objectives (Figs. S9 and S10). On the 70% homology-filtered DeepPBS benchmark, the full model achieved a mean JSD of 0.069, compared with 0.114 after replacing pretrained ESM-2 representations, 0.079 without the local CNN, 0.080 without cross-attention, and 0.080 without sequence augmentation (Fig. S9). Loss ablations also increased motif-region error: mean JSD rose from 0.0698 for the full objective to 0.0805 without background regularization, 0.0755 without the DBD-classification loss, and 0.0782 without the contrastive loss (Fig. S10). Removing the DBD-classification loss additionally reduced DBD/non-DBD discrimination, indicating that the auxiliary objectives contribute differently to motif reconstruction and representation learning.

To determine whether the model’s learned cross-attention features are associated with physical protein–DNA recognition interfaces, we analyzed residue-importance (RI) scores derived from the model’s cross-attention weights, with each score quantifying the attention assigned to an individual amino-acid residue during motif prediction (Fig. S7 and Fig. 2E). Using the SUH–DNA complex (PDB: 3IAG) as a representative example, high RI scores were enriched near the crystallographic DNA-binding interface (Fig. 2E). Across the broader protein–DNA structural benchmark, RI scores exhibited predominantly negative correlations with physical distance to DNA (mean Spearman *ρ* = *−*0.60) (Fig. 2F). While these attention weights do not represent direct energetic decompositions or causal specificity determinants, their systematic enrichment at DNA-proximal residues supports an association between the learned sequence representation and protein–DNA interfaces (Fig. S6).

Finally, Seq2PWM retained predictive signal in leave-one-species-out evaluations, including after restricting held-out species to progressively lower-similarity subsets (Fig. S3). These results support cross-species transfer of sequence-derived predictive information, while the increasing error at stricter identity thresholds also indicates that performance remains dependent on distance from the training distribution.

### Seq2PWM extends sequence-based motif prediction to cooperative TF pairs

Many regulatory elements are recognized cooperatively by pairs of TFs, whose composite DNA-binding specificity can depend on partner identity, motif orientation, spacing, DNA shape, and DNA-facilitated interactions [14, 15]. To model these pair-specific binding preferences, we applied Seq2PWM to paired DBD sequences and curated a dataset of compact TF-pair composite motifs, thereby focusing the analysis on local joint recognition. To rigorously evaluate generalization to new TF combinations, we constructed a low-homology test set in which every test pair had low sequence similarity to all training pairs (Fig. S8A–D). Because monomer observations were retained, this split evaluates generalization to new low-homology TF combinations rather than requiring both component TFs to be entirely unseen.

Seq2PWM was compared with random motif assignment, homology-based motif transfer, monomer-PWM concatenation, and DeepMotifSyn [28] (Fig. 3A). DeepMotifSyn is an arrangement-aware learned baseline whose U-Net generates heterodimeric motif candidates across alternative motif orientations and overlap or spacing configurations, followed by a learned evaluator that scores the resulting candidates. Unlike Seq2PWM, DeepMotifSyn requires experimentally determined monomer motifs and a supported dimer-family label as input. Each accuracy comparison was restricted to pairs that could be evaluated by both Seq2PWM and the corresponding comparator. Among all 161 test pairs, Seq2PWM achieved a lower JSD than homology-based motif transfer for 103 pairs (64.0%). Among the 152 pairs with available monomer PWMs, Seq2PWM achieved a lower JSD than monomer-PWM concatenation for 111 pairs (73.0%). Among the 79 pairs supported by the released DeepMotifSyn family vocabulary, Seq2PWM achieved a lower JSD for 54 pairs (68.4%), whereas DeepMotifSyn achieved a lower JSD for 15 pairs (19.0%); the remaining 10 pairs (12.7%) showed comparable performance (Fig. S8E). These results show that Seq2PWM not only outperformed the comparison methods on the shared evaluable subsets but also provides greater practical utility and broader applicability, because it requires neither experimentally determined monomer PWMs nor prior TF-family information and therefore does not impose family-specific input restrictions.

**Figure 3:**
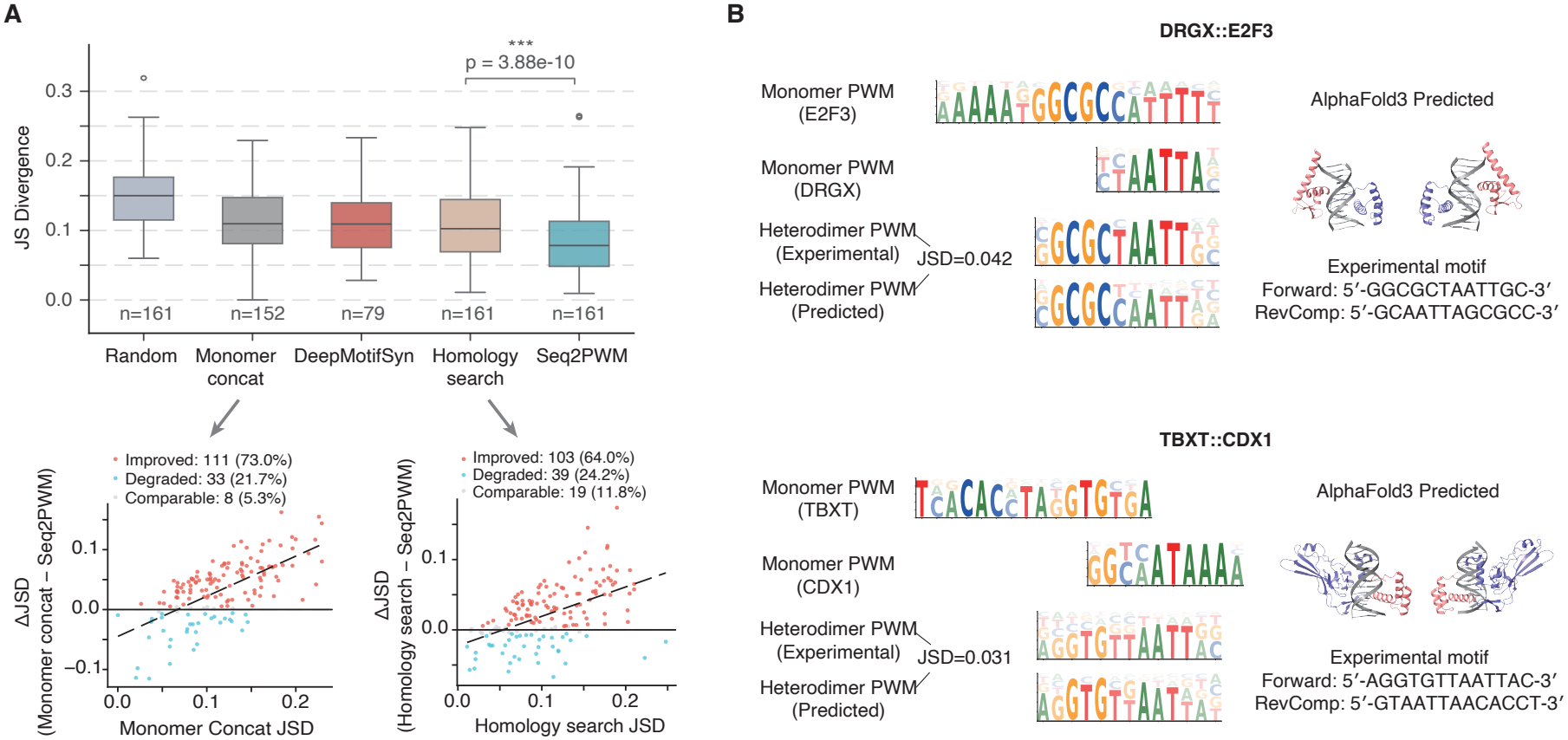
Evaluation of Seq2PWM for TF-pair composite-motif prediction. **A**, Top, performance comparison of JSD between experimental TF-pair composite PWMs and predictions from random motif assignment, monomer-PWM concatenation, DeepMotifSyn, homology-based motif transfer, and Seq2PWM. Random, homology-based transfer, and Seq2PWM were evaluated on all 161 test pairs; monomer-PWM concatenation was available for 152 pairs and DeepMotifSyn for 79 pairs with compatible monomer-motif inputs. The shown *P* value is a one-sided paired Wilcoxon signed-rank test comparing Seq2PWM with homology-based transfer on the 161 matched pairs. Bottom, paired differences in JSD between each baseline and Seq2PWM plotted against the corresponding baseline JSD for individual TF pairs. The left panel compares Seq2PWM with monomer-PWM concatenation, and the right panel compares Seq2PWM with homology-based motif transfer. Positive ΔJSD values indicate lower prediction error for Seq2PWM, negative values indicate lower error for the corresponding baseline, and values near zero indicate comparable performance. **B,** Representative TF-pair composite-motif predictions for DRGX-E2F3 and TBXT-CDX1 compared to their experimental ground truths. Experimental monomer PWMs and TF-pair composite PWMs, Seq2PWM-predicted composite PWMs, the corresponding JSD values, and AlphaFold 3-predicted protein–DNA structures are shown.

For representative TF pairs, including DRGX–E2F3 and TBXT–CDX1, Seq2PWM accurately reconstructed their composite motifs (Fig. 3B). Furthermore, the residues assigned high importance by Seq2PWM substantially overlapped with the structural protein–DNA interfaces predicted by AlphaFold 3 [29] (Fig. S8G). Reversing the input order produced similar errors across the 161 test pairs (Spearman *ρ* = 0.975; median absolute paired difference, 0.006 JSD; Fig. S8F). While predicting composite specificity remains challenging due to the complex influences of DNA shape, flexible linkers, and indirect cooperativity, these results support the feasibility of predicting TF-pair composite motifs directly from paired protein sequences.

### Seq2PWM distinguishes DNA-binding domains and maps TF motif conservation across candidate homologues

Seq2PWM’s auxiliary classification head was evaluated on the independent TF/non-TF benchmark used in the ESM-DBP study [30], comprising 106 TFs and 106 non-TFs. After excluding benchmark sequences from Seq2PWM training, the model achieved a ROC–AUC of 0.970 and a Matthews correlation coefficient (MCC) of 0.868, correctly classifying 198 of 212 proteins (Fig. 4A). Seq2PWM performed slightly below ESM-DBP (ROC–AUC 0.981 and MCC 0.924) but exceeded the specialized TF-prediction methods evaluated in the same comparison, including DeepTFactor [31] (0.942 and 0.755), TFPred [32] (0.911 and 0.661), and the two-step recurrent-network model of Wang et al. [33] (0.913 and 0.727). Furthermore, this classification output is directly reflected in the predicted motif: sequences classified as DBD-positive yielded substantially lower-entropy PWMs than those classified as DBD-negative, linking the model’s recognition of a putative DBD to its ability to infer a constrained nucleotide preference (Fig. 4B).

**Figure 4:**
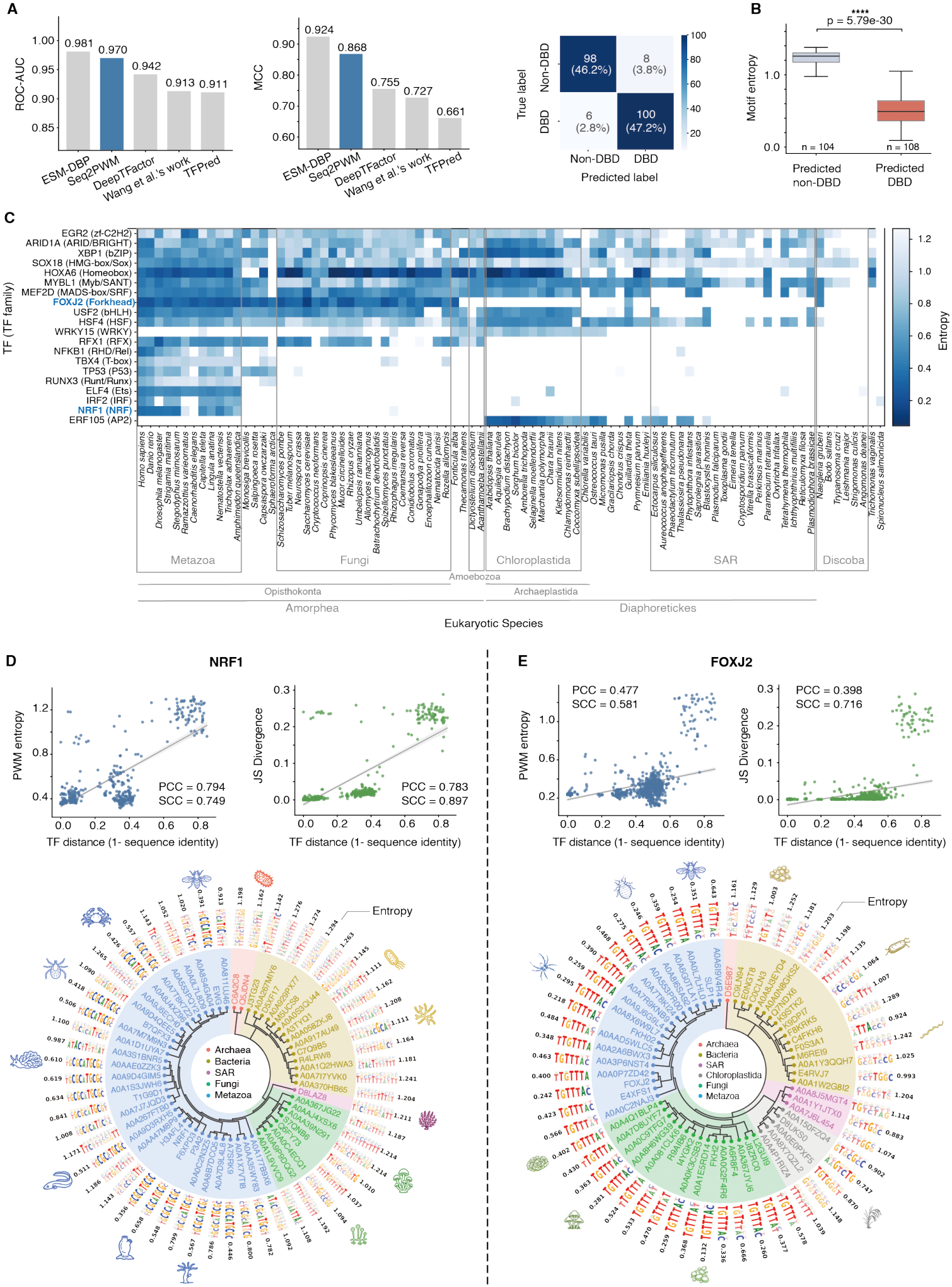
Seq2PWM captures TF identity and maps evolutionary conservation of DNA-binding specificity. **A**, TF/non-TF classification on the independent ESM-DBP benchmark. Bar plots show ROC–AUC and Matthews correlation coefficient (MCC), and the confusion matrix summarizes Seq2PWM predictions for 106 TFs and 106 non-TFs. Comparison methods: ESM-DBP [30], DeepTFactor [31], TFPred [32], and Wang et al. [33]. **B,** Motif entropy distributions for sequences classified as DBD-positive or DBD-negative. Groups were compared using a two-sided Mann–Whitney *U* test. **C,** Cross-species distribution of predicted motif entropy for candidate homologues of 20 representative TFs. The sliding-window length for each TF matched that of its trimmed human reference motif. Darker shading indicates lower entropy. In the current visualization, white can indicate either that no candidate passed the search filters or that a retained candidate received a high-entropy prediction. **D,E,** Exploratory analyses of NRF1 **(D)** and FOXJ2 **(E)** candidate homologues. Upper panels relate protein distance from the human reference to motif entropy and JSD. Lower panels show species trees annotated with the minimum-entropy prediction window and its entropy value. Taxonomic groups are indicated by color, and tree topology follows the Open Tree of Life.

As an exploratory application, we applied Seq2PWM to candidate homologues of representative TFs across a broad range of species [34]. The resulting prediction landscape showed qualitative correspondence with reported taxonomic distributions of major TF classes (Fig. 4C). For example, low-entropy predictions occurred for C2H2 zinc-finger, bZIP, and homeobox candidates across multiple eukaryotic lineages, whereas low-entropy NRF1-, ETS-, and IRF-like predictions were observed primarily among metazoan candidates.

NRF1 and FOXJ2 illustrated contrasting evolutionary patterns. Low-entropy NRF1-like motifs were largely restricted to metazoans, and both motif entropy and divergence from the human NRF1 motif increased strongly with protein sequence distance (Fig. 4D). In contrast, FOXJ2-seeded Forkhead homologues retained informative Forkhead-like motifs across metazoan and fungal lineages, with weaker associations between protein distance and motif divergence (Fig. 4E). Complementary analyses using species divergence time from *Homo sapiens* are presented in Fig. S12B,C. These analyses demonstrate that Seq2PWM can effectively complement traditional sequence homology searches by providing a motif-level readout, enabling researchers to generate testable hypotheses about the evolutionary emergence, conservation, and divergence of TF binding specificities.

## Discussion

Seq2PWM addresses the growing disparity between the number of available protein sequences and the more limited set of experimentally resolved binding motifs or protein–DNA structures. By generating motif probability matrices directly from sequence, the framework provides a scalable complement to homology- and structure-based approaches. Performance across cluster-controlled cross-validation, the independent plant collection, and leave-one-species-out evaluations supports transfer to withheld proteins under the stated filtering procedures. For experimentally supported TF pairs, joint sequence modeling provides a route to composite-motif prediction without requiring measured monomer motifs as input.

The model’s cross-attention mechanism provides an interpretable link between protein sequence and motif output. Attention-derived importance scores should be treated as model-generated hypotheses rather than direct thermodynamic measures, physical contact maps, or causal determinants of nucleotide specificity. Their enrichment near annotated DBDs and DNA-proximal residues suggests that they can be used to prioritize candidate recognition residues for experimental testing, but residue-level specificity-changing effects require independent perturbation data for validation.

Several limitations define the current scope of the framework. First, standard PWMs assume positional independence and cannot represent higher-order nucleotide dependencies, variable motif syntax, or all alternative binding modes [43, 44]. The reported minimum JSD also uses the reference motif length and selects the best position, orientation, and retained reference; it tests recovery of at least one annotated mode rather than complete recovery of a TF’s specificity. Second, the fixed output window does not explicitly infer the occupied DNA footprint, and the present work does not test whether an automatically extracted predicted motif ranks independently measured bound versus unbound DNA sequences. Third, the TF-pair benchmark evaluates known positive pairs and does not predict whether arbitrary TFs cooperate or isolate partner-dependent nucleotide changes. Finally, the cross-species survey is exploratory: motif entropy is not a measure of functional competence, and the predicted evolutionary patterns require independent biochemical validation. Future iterations could integrate richer probabilistic sequence representations, structural geometries, and calibrated uncertainty. In its current form, Seq2PWM is best viewed as a scalable generator of experimentally testable motif and residue-prioritization hypotheses from protein sequence.

## Materials and Methods

### PWM and Protein Data Curation

We curated a comprehensive dataset of TF binding specificities and corresponding protein sequences for model training and validation. Position weight matrices (PWMs) were retrieved primarily from two high-quality public resources: the JASPAR 2026 CORE database [5], which contributed 4,206 TF-binding motifs, and HOCOMOCO v14 [6], which contributed 1,595 human and mouse TF-binding motifs. Because these resources did not provide prokaryotic transcription factors, we additionally collected prokaryotic TF-binding motifs from PRODORIC [35]. As the level of experimental support varied among PRODORIC records, we retained only motifs with a source-reported enrichment count greater than 10. This quality-control step yielded 54 PRODORIC motifs for downstream analysis. These motifs from PRODORIC were used exclusively for the evolutionary analysis and were not included in the main Seq2PWM training or evaluation datasets.

Each motif entry was matched to its corresponding TF using the UniProt identifier provided by the source database. After integrating these resources and removing identical PWM duplicates, we retained a total of 5,619 PWM entries corresponding to 2,680 unique eukaryotic TFs for model training and validation.

Corresponding full-length protein sequences and functional domain annotations for all TFs were retrieved from the UniProt Knowledgebase (UniProtKB) [36]. We defined the DBD interval for each TF using a standardized annotation-based rule: the full DBD region was set to the sequence spanning from the minimum start position to the maximum end position of all annotated DNA-binding-related features, including (1) explicitly annotated “DNA-binding regions”, (2) known DBD family domains (e.g., bHLH, bZIP, homeodomain, and MADS-box), and (3) zinc-finger domains associated with sequence-specific DNA binding. To ensure data quality and model robustness, we applied a strict length filter: only TFs with annotated DBDs of 20–1,000 amino acids (AA) were retained for downstream analysis. TFs with no annotated DBDs, or DBDs outside this length range, were excluded as low-quality samples.

After filtering, our final curated dataset comprised 2,680 unique TFs with valid DBDs and a total of 5,619 TF–PWM pairs, all of which were used for model training and validation. All retained monomer motifs were at most 35 bp long; therefore, no motif was truncated or excluded because of the model’s fixed 35-position output. For model training, each unique TF DBD sequence was paired with all of its corresponding PWMs as independent training samples. For model validation, the predicted PWM for each test TF was compared with all of its retained ground-truth PWMs, with the minimum Jensen–Shannon divergence (JSD) across all comparisons reported as the final performance metric, thereby reflecting the model’s ability to capture any of the TF’s biologically relevant binding specificities.

### Structure-based model benchmark set curation

For benchmarking against the state-of-the-art structure-based model DeepPBS, we used the full benchmark dataset from the original DeepPBS study, comprising 130 protein–DNA complex PDB entries with matched PWM labels. Protein sequences were extracted from the RCSB PDB database, and sequence deduplication yielded 68 unique protein sequences for the final benchmark set. Unless otherwise stated, all DeepPBS comparisons reported in the main text used the standard model that combines groove and shape readouts without incorporating DNA sequence information. To ensure consistency with the original DeepPBS evaluation, we used the reference PWMs provided with the DeepPBS benchmark dataset as the experimental ground truth. For proteins associated with multiple reference PWMs, performance was evaluated using the minimum JSD between the predicted PWM and any corresponding reference PWM.

### Monomer Baselines

For the monomer benchmark, Seq2PWM was compared with random motif assignment and homology-based motif transfer in addition to Similarity Regression and DeepPBS. For the random baseline, one experimentally determined PWM was randomly selected from the training set for each test TF and used as its predicted motif. For the homology-based transfer baseline, each test TF was searched against the training TF sequences, and the training TF with the highest sequence identity to the test TF was identified. The experimentally determined PWM associated with this nearest training TF was then transferred to the test TF as its predicted motif.

### Residue-importance and structural proximity analysis

Residue-importance (RI) scores were obtained directly from the model’s cross-attention weights. For each residue, RI was calculated as the mean attention weight across the 35 PWM query positions, with attention weights averaged across the eight attention heads. For protein–DNA structures, the physical proximity of each protein residue to DNA was calculated from the corresponding PDB structure as the minimum Euclidean distance between protein and DNA backbone atoms. Spearman rank correlations between RI and residue–DNA distance were computed separately for each protein–DNA complex, and the reported mean *ρ* was calculated as the arithmetic mean of the per-complex correlation coefficients.

### Similarity Regression baseline

Similarity Regression (SR) was evaluated using the published pretrained family-specific models [17]. Test and training TF sequences were assigned to DBD families and aligned to the corresponding Pfam models. For each supported test TF, SR scores were calculated against all training TFs from the same family, and the PWM of the highest-scoring training TF was used as the prediction. SR models were applicable to 42 of the 68 DeepPBS benchmark proteins. These predictions were evaluated using the same orientation-aware JSD procedure as the other methods.

### Independent Test Set Curation

To evaluate Seq2PWM on an independent plant transcription factor (TF) collection, we curated a test set from the EEADannot library within footprintDB [27] (2026 latest update, https://github.com/eead-csic-compbio/EEADannot), a specialized resource for manually curated plant cis-regulatory elements and TF binding specificities. The EEADannot database provides full-length TF protein sequences and their corresponding PWMs. We first extracted all entries with both valid full-length protein sequences and paired PWM annotations, resulting in an initial set of 678 unique protein indices.

To reduce overlap with the training resource and define a homology-controlled independent set, we performed a homology filtering step against our full training dataset using MMseqs2 [37]. For each query TF sequence from EEADannot, we searched against all TF sequences in the training set with default alignment parameters. The best hit was defined as the match with the minimum E-value. Only query TFs whose best hit in the training set had a global sequence identity *<* 70% were retained, resulting in 429 protein indices. After deduplication of protein sequences, we obtained a final independent test set comprising 259 unique plant TFs. This filtering procedure used the minimum-E-value training-set hit to define the best match and retained only test TFs for which the sequence identity of that hit was *<* 70%.

### Homology-Aware Data Partitioning

To reduce sequence-homology overlap between training, validation, and test partitions, we implemented a cluster-wise 10-fold cross-validation strategy. First, all filtered DBD sequences from the 2,680 retained TFs were clustered using MMseqs2 with a sequence identity threshold of 70%, a coverage threshold of 0.8, and default alignment parameters. The resulting sequence clusters were randomly assigned to 10 mutually exclusive folds, with all sequences from the same cluster restricted to a single fold so that cluster members could not be split across partitions. In each cross-validation round, eight folds were used for model training, one fold was used for validation and model selection, and the remaining fold was held out for testing. The procedure was repeated such that each fold served as the test set once. Final cross-validation performance metrics were calculated by aggregating predictions from the 10 held-out test folds, thereby covering the entire filtered dataset.

For each cross-validation round, we implemented a nested validation strategy to keep checkpoint selection separate from the held-out test fold and reduce potential information leakage. Specifically, for the *i*-th round, fold *i* was designated as the fully held-out test set, fold (*i* + 1) mod 10 was reserved as an independent validation set exclusively for early stopping and optimal checkpoint selection, and all other folds were used for model training. The best-performing checkpoint for each round was selected solely based on the lowest PWM JSD loss on the validation set, and was then applied to generate predictions on the completely unseen test fold *i*. After completing all 10 cross-validation rounds, predictions from all 10 independent test sets were aggregated into a single unified dataset covering all 2,680 unique TFs, which was used to generate the overall performance statistics, family-wise performance comparisons, and representative motif examples presented in Fig. 2.

For benchmarking against the DeepPBS model, we applied a cluster-wise hold-out strategy to obtain a homology-controlled evaluation. To systematically assess model performance under varying levels of homology restriction, we performed MMseqs2 clustering at four distinct sequence identity thresholds: 40%, 50%, 60%, and 70%, all with a consistent coverage threshold of 0.8. For each threshold, we adopted the same exclusion rule: any cluster containing a benchmark protein was entirely removed from the training dataset. Thus, benchmark-containing clusters were excluded at the specified clustering cutoff. Detailed dataset statistics and benchmark performance results across all four homology thresholds are provided in Fig. S4.

### Positive Sequence Data Augmentation

To enhance model robustness, mitigate overfitting, and improve generalizability across variable-length input sequences, we performed data augmentation on the positive DBD sequences. For each original TF DBD sequence, we generated 10–20 variant sequences by randomly extending the DBD region with native flanking sequences extracted from the corresponding full-length TF protein, with the length of the added flanking regions randomly sampled for each variant. All sequences were standardized to the fixed 1,024-AA input length required by the model: sequences shorter than 1,024 AA were padded to 1,024 AA, while the very small number of sequences exceeding 1,024 AA were randomly cropped to a 1,024-AA segment during the model input stage.

### Negative Sample Construction

To support the multi-task learning framework and enable the model to discriminate functional DBD sequences from non-binding sequences, we constructed two sets of negative samples for model training and cross-validation evaluation. We applied strict length distribution matching between positive and negative samples to eliminate sequence length as a confounding factor for classification; the protein sequence length distribution of the positive and negative datasets is provided in Fig. S1E.

#### 1. Training Negative Samples

We curated two categories of non-binding sequences for model training, with the length distribution of all extracted segments strictly matched to that of the positive DBD sequences:

**TF non-DBD sequences:** Random sequence segments extracted from the non-binding regions of full-length TF sequences (outside the annotated DBD interval), with no overlap with any DNA-binding related functional domains.

**Non-TF sequences:** Random sequence segments extracted from full-length UniProtKB proteins with no DNA-binding-related Gene Ontology (GO) annotations. These sequences were used operationally as negatives for the auxiliary classifier; absence of a DNA-binding annotation is not treated as experimental evidence that a protein cannot interact with DNA.

In total, we curated 2,000 unique negative source proteins (1,000 for TF non-DBD sequences, 1,000 for Non-TF sequences). For each source sequence, we generated 10–15 variant segments via random cropping, resulting in a final set of 23,317 augmented negative training sequences. All negative training samples were assigned the binary classification label (is_dbd=0), with no PWM-related labels. Negative samples received no direct PWM-reconstruction or background loss. They nevertheless updated the shared encoder parameters through the auxiliary DBD-classification and contrastive objectives.

#### 2. Cross-Validation Test Negative Samples

For the cluster-wise 10-fold cross-validation, we curated an independent set of 2,000 negative test sequences (1,000 TF non-DBD sequences, 1,000 Non-TF sequences), with 1 sequence per source protein and no data augmentation applied. The length distribution of these test sequences was also strictly matched to that of the positive test samples in each fold. For each held-out test fold, 200 negative samples (100 TF non-DBD, 100 Non-TF) were added to the test set to evaluate the model’s DBD/non-DBD discrimination performance.

### Model Architecture and Training Overview

Residue-level representations were computed once from the final hidden layer of the pretrained ESM-2 650M model and stored in a sequence-indexed cache; ESM-2 was not fine-tuned during Seq2PWM training. For a monomer, the cached representation of the single chain was used directly. For a TF pair, the two chains were embedded separately by ESM-2 and then concatenated in the supplied order. A learned 8-dimensional chain-identity embedding (padding, chain 1, or chain 2) was concatenated to every residue representation before the shared convolutional encoder. Seq2PWM maps these masked, chain-aware features to a fixed 35 *×* 4 nucleotide-probability matrix through a local convolution and cross-attention from 35 learnable DNA-query vectors. The cross-attention distribution also defines an attention-weighted protein representation used by auxiliary DBD-classification and contrastive-learning heads. The primary objective combines orientation- and position-invariant motif JSD with non-motif background regularization. The model was implemented in PyTorch 2.3.1 [38], trained with distributed mixed precision on NVIDIA A100 GPUs, and selected using validation motif JSD. Full tensor definitions, layer dimensions, dropout settings, loss equations, minibatch positive-pair construction, optimizer settings, and pseudocode are provided in the Supplementary Methods and Algorithms 1 and 2.

### Evaluation Metrics

#### PWM Prediction Performance

All motif matrices were converted or normalized to position probability matrices (PPMs) before JSD calculation. For consistency with common motif terminology and the Seq2PWM naming convention, we refer to these motif representations as PWMs throughout the manuscript unless otherwise specified. The similarity between predicted and experimental motif matrices was quantified using Jensen–Shannon divergence (JSD).

#### Jensen–Shannon divergence (JSD)

For two aligned PWMs, *P* and *Q*, each of length *L*, the position-averaged Kullback–Leibler divergence was defined using natural logarithms as

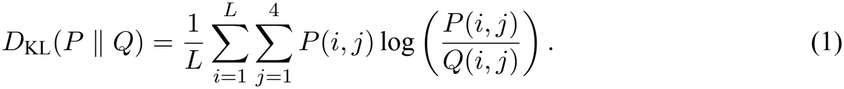

The JSD was then calculated as

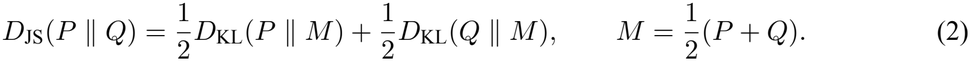

Before evaluating the logarithms, 10^-10^ was added to each nucleotide probability for numerical stability, thereby avoiding undefined operations at zero probability. A sliding-window procedure was used to identify the optimal alignment between the predicted and ground-truth PWMs. Both the forward and reverse-complement orientations were considered, and the minimum position-averaged JSD across all valid alignments was reported. Lower JSD values indicate greater similarity between the predicted and ground-truth motifs.

#### DBD Classification Performance

The model’s ability to discriminate DBD and non-DBD sequences was evaluated using standard binary classification metrics, including Area Under the Receiver Operating Characteristic Curve (AUC), Area Under the Precision–Recall Curve (AUPRC), F1 Score, Precision, Recall, Specificity, and Accuracy.

### Heterodimer Dataset Curation

Heterodimeric transcription factor binding motifs were collected from JASPAR 2026 and the CAP-SELEX datasets published in 2015 and 2025. The initial collections contained 158, 618, and 1,334 heterodimer motif matrices, respectively. To exclude motifs with long intervening spacers, positions located between the two informative motif blocks and having an information content below 0.2 bits were defined as internal gap positions. Only PFMs containing an internal gap of no more than four consecutive positions were retained. Motifs with longer gaps were excluded because such extended spacing may reflect DNA-shape-dependent or higher-order binding effects that are difficult to infer directly from protein sequence using the current model.

After identifier harmonization, gap-length filtering, quality control, and removal of redundant entries, 153 JASPAR motifs, 522 CAP-SELEX 2015 motifs, and 1,130 CAP-SELEX 2025 motifs were retained. Cross-source integration and deduplication yielded a final dataset of 1,784 experimentally determined heterodimer PFMs, representing 1,188 unique TF pairs composed of 322 unique TFs (Fig. S8A). All retained heterodimer motifs were at most 35 bp long, so none required truncation or exclusion because of the fixed output length. Heterodimer pairs were canonicalized such that A–B and B–A were treated as the same TF pair.

### Low-Homology Heterodimer Test-Set Construction

To construct a low-homology heterodimer test set, we first calculated pairwise sequence identities among the 322 unique monomer DBD sequences. All-versus-all global sequence alignment was performed using the PairwiseAligner implementation in Biopython [39], with a match score of 1.0, mismatch score of 0, gap-opening penalty of *−*1.0, and gap-extension penalty of *−*0.1.

For two heterodimers A–B and C–D, identities were calculated under both possible chain assignments:

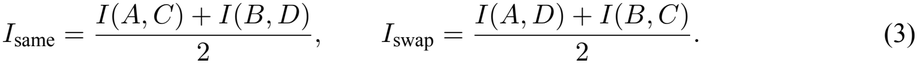

The heterodimer-level identity was defined as the higher of these two values. For each heterodimer, we then calculated its maximum identity to every other heterodimer in the complete dataset. Heterodimers with a maximum identity below 70% were assigned to the low-homology test set (Fig. S8B,C). This procedure identified 161 test TF pairs, each of which had less than 70% identity to every other heterodimer in the dataset. The remaining 1,027 TF pairs and their associated experimental PWMs were used as the heterodimer training set. All PWMs associated with the 161 test heterodimers were excluded from heterodimer training and model selection.

The split was defined at the heterodimer-pair level. All monomer training data were retained, including monomer TFs that occurred as components of test heterodimers. For the heterodimer experiments, Seq2PWM was trained *de novo* by jointly using the complete monomer training dataset and the 1,027 heterodimer training pairs, without initialization from a monomer-only checkpoint. Thus, this evaluation was designed to assess generalization to low-homology heterodimer combinations rather than to completely unseen monomer proteins.

### Heterodimer Baselines and Performance Evaluation

Seq2PWM was evaluated on the 161 low-homology heterodimer TF pairs and compared with four baseline approaches.

The random baseline randomly selected one experimentally determined heterodimer PFM from the heterodimer training set for each test pair. The monomer-PWM concatenation baseline was constructed by directly concatenating the experimentally determined PWMs of the two constituent monomer TFs, without modelling interactions between the two DBDs. This baseline was evaluated for the 152 test heterodimers for which experimental PWMs were available for both monomer components. The homology-based motif transfer baseline identified, for each test heterodimer, the heterodimer in the training set with the highest heterodimer sequence identity, calculated using the orientation-aware identity definition described above. The experimental PWM associated with this nearest training heterodimer was then transferred to the test pair as its predicted motif.

DeepMotifSyn was included as an arrangement-aware monomer-motif baseline. DeepMotifSyn takes a pair of monomer PPMs as input, generates heterodimeric motif candidates across multiple relative orientations and overlap/spacing configurations, and scores the candidates with a learned evaluator [28]. In our benchmark, compatible monomer-motif inputs were available for 79 of the 152 test pairs, so DeepMotifSyn is reported for this subset only. Of the other 73 pairs with monomer motifs, 34 contained at least one TF family without a corresponding DeepMotifSyn family label, whereas 39 had individually recognized families whose combination was absent from the supported dimer-family vocabulary. For each retained pair, we used the released pretrained U-Net generator and XGBoost evaluator without additional training, and the candidate receiving the highest evaluator score was selected. The predictions were evaluated with the same JSD alignment procedure used for all other methods.

For Seq2PWM, the PWM was predicted directly from the two monomer DBD sequences without using experimentally determined monomer or heterodimer motifs as input. Predicted and baseline PWMs were compared with the experimental heterodimer PWMs using JSD. A sliding-window alignment was applied in both the forward and reverse-complement orientations, and the minimum JSD across all valid alignments was reported. For test heterodimers associated with multiple experimental PWMs, the minimum JSD across all available ground-truth motifs was used as the final score. Lower JSD values indicate greater agreement with the experimental binding specificity.

Performance improvement relative to a baseline was calculated as

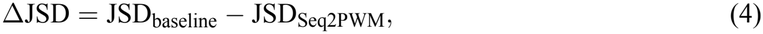

such that positive values indicate better performance by Seq2PWM.

### Evolutionary analysis of TF DNA-binding specificity

#### Independent TF/non-TF classification benchmark

The independent TF-prediction benchmark reported with ESM-DBP [30] was used to evaluate the auxiliary classification output of Seq2PWM. The benchmark contained 106 TF and 106 non-TF protein sequences. Because the auxiliary Seq2PWM head was trained using DBD-positive and operational negative sequence labels, TF and non-TF proteins were treated as positive and negative benchmark classes, respectively, for this analysis. This benchmark evaluates consistency with the TF/non-TF labels and does not imply that every non-TF protein is experimentally established to lack DNA-binding activity.

To prevent direct overlap with model training, all benchmark proteins matching entries in the Seq2PWM training resource were removed before retraining. Classification probabilities were obtained from the auxiliary DBD-classification head, and a threshold of 0.5 was used to assign binary labels. Performance was evaluated using the area under the receiver operating characteristic curve (ROC–AUC), Matthews correlation coefficient (MCC), and the confusion matrix. Performance values for the comparison methods were obtained from the ESM-DBP study.

#### PWM entropy calculation

For a predicted PWM, the Shannon entropy at position *i* was calculated as

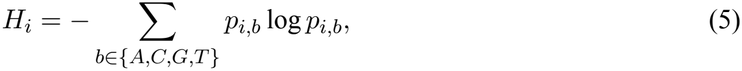

where *p_i,b_* denotes the predicted probability of nucleotide *b* at position *i*.

Natural logarithms were used for the entropy values reported in this analysis, and 10*^−^*^10^ was added inside the logarithm for numerical stability. The information-content calculation used later for motif trimming is explicitly in bits and therefore uses log_2_.

Motif entropy was defined as the minimum mean positional entropy across all valid sliding windows within the 35-position Seq2PWM output. For the classification analysis in Fig. 4B, a fixed window length of 8 bp was used. Lower motif entropy indicates a more constrained predicted nucleotide preference.

#### Identification of candidate homologues

Twenty TFs representing distinct DBD families were selected as reference queries. The DBD sequence of each reference TF was used to search archaeal, bacterial, and eukaryotic proteomes independently with HMMER [40]. When multiple candidate homologues were identified in the same species, the hit with the lowest E-value was retained.

The candidate DBD interval was defined from the region aligned by HMMER and was extended by ten amino acids at both the N- and C-terminal ends, subject to the boundaries of the full-length protein sequence. The resulting candidate sequences were supplied to Seq2PWM to generate 35-position nucleotide-probability matrices (Fig. S12A).

#### Homologue motif entropy and divergence

For each reference TF, its Seq2PWM-predicted PWM was trimmed from both termini using an information-content threshold of 0.5 bits. Information content at position *i* was calculated as

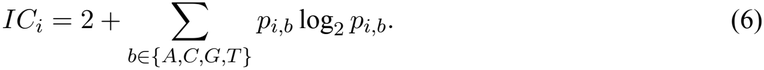

Low-information terminal positions were removed until the first and last retained positions each had an information content of at least 0.5 bits. The length of the resulting trimmed reference PWM, denoted *L_q_*, was used as the sliding-window length for all candidate homologues associated with that query TF.

Consequently, the entropy window varied among reference TFs. For example, because the trimmed FOXJ2 reference PWM was 7 bp long, all FOXJ2 candidate homologues were evaluated using a 7-bp sliding window.

For each candidate homologue, a window of length *L_q_* was moved across its 35-position predicted PWM. The mean positional entropy was calculated for every valid window, and the window with the lowest mean entropy was retained:

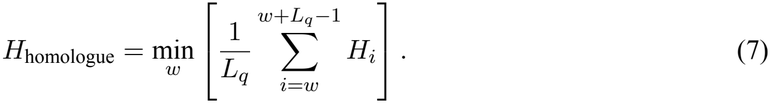

This minimum-entropy window was treated as the most specific predicted motif region for that candidate.

Motif divergence from the corresponding reference TF was quantified using JSD. The trimmed human reference PWM was compared with every window of length *L_q_* within the candidate PWM. Both the forward and reverse-complement orientations were evaluated, and the minimum position-averaged JSD across all valid windows and orientations was retained. Lower entropy indicates a more constrained predicted motif, whereas lower JSD indicates greater similarity to the binding specificity of the human reference TF.

For the cross-species heatmap, species in which no candidate passed the HMMER and sequence-quality filters were displayed in white. High-entropy predictions also approached the white end of the color scale. These are distinct outcomes: the former indicates that no candidate was retained by the search procedure, whereas the latter indicates that a retained candidate received a weakly constrained motif prediction. Neither outcome is interpreted as direct evidence that the protein lacks DNA-binding activity.

#### Protein sequence distance analysis

For each reference TF, the extracted DBD sequences of all candidate homologues were aligned together with the human reference DBD using MAFFT [41]. Sequence identity between each candidate and the corresponding reference TF was calculated from the resulting multiple-sequence alignment. Protein distance was defined as

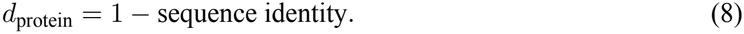

The relationships between protein distance and either motif entropy or motif JSD were evaluated using Pearson and Spearman correlation coefficients. Linear regression was used for visualization, with confidence intervals shown around the fitted lines.

#### Species-tree visualization

For the detailed NRF1 and FOXJ2 analyses, candidate DBD sequences were clustered using MMseqs2 to reduce redundancy. Species represented by the retained candidates were mapped to the Open Tree Taxonomy. Taxa that could not be resolved were excluded, and induced species trees containing the remaining taxa were obtained from the Open Tree of Life [42].

The minimum-entropy PWM window identified for each candidate was displayed at the corresponding tree tip together with its entropy value. Taxonomic groups were indicated by color. The trees were used to represent species relationships rather than protein-sequence phylogenies, and their branch lengths were not interpreted as measures of TF sequence divergence.

### Cross-Species Generalization and Zero-Shot Evaluation

To evaluate the cross-species generalizability of Seq2PWM, we aggregated predictions from all 10-fold cross-validation test sets and computed species-specific Jensen–Shannon divergence (JSD) distributions for organisms represented by *≥* 10 TFs in our dataset.

To assess zero-shot extrapolation to species excluded from model fitting, we implemented a Leave-One-Species-Out (LOSO) framework. This evaluation was applied to all target species with *≥* 10 TFs, excluding *Homo sapiens* and *Mus musculus* to focus on the model’s capacity to extrapolate across broader and more divergent evolutionary lineages. For each target species, the model was trained *de novo* on a multi-species dataset withholding all TFs belonging to that species and was subsequently evaluated on the held-out set.

To reduce and quantify similarity to conserved training homologues, we calculated the maximum global sequence identity of each held-out TF against its corresponding training set using MMseqs2. For all evaluated target species, JSD distributions were analyzed using both the full held-out set (“All TFs”) and a homology-filtered subset (*<* 70%). Furthermore, because certain organisms contained a limited number of TFs, three highly represented model organisms (*Arabidopsis thaliana*, *Drosophila melanogaster*, and *Caenorhabditis elegans*) were evaluated at progressively restrictive identity thresholds (*<* 60%, *<* 50%, and *<* 40%). These exclusions provide increasingly stringent operational tests as similarity to the training data decreases; they do not establish the absence of all evolutionary or family-level relatedness.

## Data availability

Source code and instructions for running Seq2PWM are available at https://github.com/Mingchenchen/Seq2PWM. The version used in this study, trained model checkpoints, exact training/validation/test splits, per-example predictions, and source data underlying the figures are archived on Zenodo (https://doi.org/10.5281/zenodo.23842344). Third-party data are available from the original resources cited in the manuscript and are subject to their respective licenses.

## Supplementary Data

Supplementary Information accompanies this preprint.

## Author contributions

M.C. designed research; J.L. performed research; Y.L. and Z.W. analyzed data; J.L., M.C. and Z.W. wrote the initial draft; and all authors reviewed and approved the manuscript.

