## Supplementary Information for "Prediction of DNA-binding specificity from transcription factor sequences"

Corresponding author: Mingchen Chen
E-mail: mingchenchen@cpl.ac.cn

### Supporting Methods and Analysis Notes

#### Input representation, batching, and masking

Residue-level representations were computed once with the final hidden layer of the pretrained ESM-2 650M model (`esm2_t33_650M_UR50D`) and stored in a sequence-indexed cache. The beginning- and end-of-sequence tokens added by ESM-2 were removed before the representations were cached, leaving one 1,280-dimensional vector per amino acid. These pretrained representations were treated as fixed inputs during Seq2PWM training. For a monomer, the cached representation of the single protein chain was used directly. For a heterodimer, the representations of the two component chains were concatenated in the supplied order. A learned 8-dimensional chain-identity embedding distinguished chain 1 from chain 2; index 0 was reserved for padding, index 1 denoted the first or only chain, and index 2 denoted the second chain.

Sequences were represented at a fixed length of 1,024 residues for minibatch processing. Sequences shorter than 1,024 residues were zero-padded, whereas sequences longer than 1,024 residues were randomly cropped to a contiguous 1,024-residue segment at the batching stage. Residue-level DBD annotations, when available, were cropped and padded using the identical coordinates. Negative samples had no valid motif target and therefore received no direct PWM-reconstruction or background loss; they nevertheless updated the shared encoder through the auxiliary DBD-classification and contrastive objectives.

Training motifs were stored in a fixed 35-position target tensor for batching, with the experimentally measured motif of length $L$ centered inside the tensor and the remaining positions masked. All retained monomer and heterodimer reference motifs had $L \leq 35$ bp; consequently, no collected motif required truncation or exclusion because of the fixed output length. The loss reconstructed the $L \times 4$ valid reference matrix from the mask rather than treating the padded target positions as experimentally observed nucleotide probabilities. At validation and test time, all available reference motifs for a TF were retained as a list and evaluated separately; the reference producing the lowest motif JSD was used for that TF.

#### Detailed Seq2PWM model architecture

Seq2PWM is an end-to-end deep learning framework that maps input protein sequences to TF binding specificity (PWMs), with an integrated multi-task learning framework to enhance generalizability and intrinsic biological interpretability. Seq2PWM directly outputs a column-normalized nucleotide-probability matrix (PPM); log-odds PWMs can subsequently be derived using a specified background nucleotide distribution. The model consists of five core modules:

1. **Feature Fusion and Encoding Module:** Input protein sequences are standardized to a fixed length of 1024 amino acids (AA), with a binary mask generated to distinguish valid residues from padding positions. Evolutionarily informed 1280-dimensional embeddings are generated for each residue using the pre-trained ESM-2 (650M parameters) protein language model, first masked to nullify padding signals. These masked embeddings are concatenated with learnable 8-dimensional chain ID embeddings (also masked) to integrate evolutionary features with chain-specific information.

2. **Local Feature Extraction Module:** The fused embeddings are transposed and processed through a one-dimensional convolutional layer with 512 filters, a kernel size of 5, and padding of 2 to preserve sequence length. The output is normalized via batch normalization, activated by ReLU, transposed back, and masked again to capture local sequence motifs and short-range residue interaction patterns critical for DNA binding.

3. **Cross-Attention Encoding Module:** An 8-head multi-head cross-attention mechanism is employed to selectively enrich DNA-binding-relevant features. A fixed set of 35 learnable DNA query vectors (matching the output PWM length) serves as the attention query, while the masked local features act as both the key and value. Attention calculation is masked to ignore padding positions. The module outputs attention-weighted PWM context features, which are further processed by layer normalization. Per-residue importance weights, providing intrinsic interpretability, are calculated as the mean of attention weights across all 8 attention heads and all 35 DNA query positions.

4. **PWM Prediction Main Task Head:** The layer-normalized PWM context features are fed into a multi-layer perceptron (MLP) consisting of two linear layers, a ReLU activation, and a dropout layer. The MLP maps features to a $35 \times 4$ logit matrix, and a position-wise softmax generates the final PWM, ensuring a valid probability distribution over nucleotides at each position.

5. **Multi-Task Auxiliary Learning Module:** Two auxiliary heads enhance feature learning and generalizability, both taking a weighted global protein feature as input, calculated by summing masked local features weighted by per-residue importance weights:

   **DBD Classification Head:** A binary classifier with two linear layers, ReLU activation, and interleaved dropout for regularization. It outputs a probability score indicating whether the input sequence is a functional DBD and is optimized via binary cross-entropy loss.

**Algorithm 1** Seq2PWM forward pass

**Input:** ESM-2 residue features $\mathbf{E}$; chain indices $\mathbf{a}$; valid-residue mask $\mathbf{M}$
**Input:** learnable DNA queries $\mathbf{Q}_0 \in \mathbb{R}^{1\times 35\times 512}$
**Output:** predicted PWM $\widehat{\mathbf{P}}$; residue importance $\mathbf{r}$; DBD logit $\mathbf{d}$; normalized projection $\mathbf{z}$

// Masked, chain-aware residue encoding
$\widetilde{\mathbf{E}} \leftarrow \mathbf{E} \odot \mathbf{M}$
$\mathbf{C} \leftarrow \text{Embedding}(\mathbf{a}) \odot \mathbf{M}$
$\mathbf{X} \leftarrow \text{Concat}(\widetilde{\mathbf{E}}, \mathbf{C})$
$\mathbf{H} \leftarrow \text{Mask}(\text{Dropout}_{0.2}(\text{ReLU}(\text{BN}(\text{Conv1D}_{k=5}(\mathbf{X})))), \mathbf{M})$

// DNA-query cross-attention and PWM prediction
$\mathbf{Q} \leftarrow \text{ExpandBatch}(\mathbf{Q}_0)$
$\mathbf{V} \leftarrow \text{Dropout}_{0.3}(\mathbf{H})$
$(\mathbf{U}, \mathbf{A}) \leftarrow \text{MultiHeadAttention}_{h=8}(\mathbf{Q}, \mathbf{H}, \mathbf{V}, \neg\mathbf{M})$
$\mathbf{U} \leftarrow \text{LayerNorm}(\mathbf{U})$
$\mathbf{Z}_{\text{PWM}} \leftarrow \text{Linear}_{256\rightarrow 4}(\text{Dropout}_{0.2}(\text{ReLU}(\text{Linear}_{512\rightarrow 256}(\mathbf{U}))))$
$\widehat{\mathbf{P}} \leftarrow \text{Softmax}(\mathbf{Z}_{\text{PWM}};\ \text{nucleotide axis})$

// Shared representation for the auxiliary tasks
$\mathbf{r} \leftarrow \text{Mean}(\mathbf{A};\ \text{DNA-query axis})$
$\mathbf{g} \leftarrow \sum_n \mathbf{H}_{:,n,:} \odot \mathbf{r}_{:,n}$
$\mathbf{d} \leftarrow \text{DBDClassifier}(\mathbf{g})$
$\mathbf{z} \leftarrow \text{L2Normalize}(\text{ProjectionHead}(\mathbf{g}))$
**return** $\widehat{\mathbf{P}}, \mathbf{r}, \mathbf{d}, \mathbf{z}, \mathbf{A}$

**Contrastive Learning Projection Head:** A linear projection head with two linear layers and ReLU activation. Output projection features are $\ell_2$-normalized, and the head is optimized via normalized temperature-scaled cross-entropy loss to learn generalizable sequence representations.

##### Implementation-level tensor flow

For a minibatch of size $B$, the principal tensors have the following shapes:

$$
\begin{aligned}
\mathbf{E} &\in \mathbb{R}^{B\times N\times 1280}, & \mathbf{C} &\in \mathbb{R}^{B\times N\times 8}, \\
\mathbf{H} &\in \mathbb{R}^{B\times N\times 512}, & \mathbf{Q} &\in \mathbb{R}^{B\times 35\times 512}, \\
\mathbf{A} &\in \mathbb{R}^{B\times 35\times N}, & \widehat{\mathbf{P}} &\in [0,1]^{B\times 35\times 4}.
\end{aligned}
\tag{1}
$$

Here, $\mathbf{E}$ denotes the cached ESM-2 representation, $\mathbf{C}$ the learned chain embedding, $\mathbf{H}$ the local protein features, $\mathbf{Q}$ the expanded learnable DNA queries, $\mathbf{A}$ the attention matrix after averaging over attention heads, and $\widehat{\mathbf{P}}$ the predicted nucleotide-probability matrix. Padding is suppressed before feature fusion, after the convolution, and in cross-attention through the key-padding mask.

The concatenated residue features were processed by the 512-channel convolution, batch normalization, ReLU, and feature dropout with probability 0.2. Before cross-attention, dropout with probability 0.3 was applied to the value tensor, while the multi-head attention module used internal dropout of 0.15. The PWM head was $512 \rightarrow 256 \rightarrow 4$ with ReLU and dropout of 0.2. The DBD-classification head was $512 \rightarrow 128 \rightarrow 1$ with dropout of 0.3 before each linear layer, and the contrastive projection head was $512 \rightarrow 512 \rightarrow 128$ followed by $\ell_2$ normalization.

The residue-importance vector for sample $b$ was

$$
r_{b,n} = \frac{1}{35} \sum_{t=1}^{35} A_{b,t,n}, \tag{2}
$$

where the attention weights returned by the implementation were already averaged over the eight heads. The global protein representation supplied to both auxiliary heads was the attention-weighted sum

$$
\mathbf{g}_b = \sum_{n=1}^{N} r_{b,n} \mathbf{H}_{b,n}. \tag{3}
$$

Thus, the residue-importance profile and the auxiliary predictions were derived from the same cross-attention distribution used to construct the PWM context, rather than from an independently fitted attribution model.

### Detailed training objective and optimization

The model was implemented using PyTorch 2.3.1 and trained on Linux servers equipped with NVIDIA A100 GPUs. Distributed Data Parallel (DDP) training with the NCCL backend was employed for efficient multi-GPU acceleration, and mixed precision training (AMP) was used to reduce memory usage and speed up computation. All random seeds were set to 42 for full reproducibility.

#### Loss function

The model was optimized using a composite loss function combining main PWM prediction losses and auxiliary multi-task losses with pre-defined weights.

**JSD Loss:** Seq2PWM generates a fixed 35-position nucleotide-probability matrix. For a reference motif of length $L$, position-averaged JSD was calculated for every valid length-$L$ window of the predicted matrix in both the forward and reverse-complement orientations. The window and orientation yielding the minimum JSD were selected for optimization (weight $= 1.0$). This alignment procedure allows motifs of different annotated lengths to be represented within the fixed output window.

**Background Regularization Loss:** Positions outside the selected reference-motif window were regularized towards the uniform nucleotide distribution (0.25,0.25,0.25,0.25). The regularization weight was set to 0.1 during the first five epochs and 0.2 thereafter. This term encourages the complete 35-position output to contain a localized informative segment surrounded by low-information background positions.

**DBD Classification Loss:** Binary cross-entropy (BCE) loss for discriminating functional DBDs from non-binding sequences (weight $= 0.01$).

**Contrastive Loss:** A normalized temperature-scaled cross-entropy (NT-Xent) variant loss with a temperature of $0.1$, designed to pull representations of DBD sequences closer together while pushing non-DBD representations apart (weight $= 0.1$).

#### Mathematical specification of the losses

Let $\widehat{\mathbf{P}} \in [0,1]^{W \times 4}$ be one prediction with $W = 35$, and let $\mathbf{Y} \in [0,1]^{L \times 4}$ be a valid reference motif. For nucleotide distributions $\mathbf{p}$ and $\mathbf{q}$, the implementation used natural logarithms and computed

$$\mathrm{JSD}(\mathbf{p}, \mathbf{q}) = \frac{1}{2} D_{\mathrm{KL}}(\mathbf{p} \| \mathbf{m}) + \frac{1}{2} D_{\mathrm{KL}}(\mathbf{q} \| \mathbf{m}), \qquad \mathbf{m} = \frac{\mathbf{p} + \mathbf{q}}{2}, \tag{4}$$

after adding $10^{-10}$ for numerical stability. The motif-reconstruction term was

$$\mathcal{L}_{\mathrm{motif}} = \min_{o \in \{\mathrm{forward}, \mathrm{RC}\}} \min_{0 \le s \le W-L} \frac{1}{L} \sum_{i=1}^{L} \mathrm{JSD}\left(\mathbf{Y}_i, \widehat{\mathbf{P}}^{(o)}_{s+i}\right), \tag{5}$$

where RC reverses the position axis and exchanges the nucleotide channels $A \leftrightarrow T$ and $C \leftrightarrow G$.

The motif was centered only in the padded training target, not hard-coded at the output. Let $(s^\star, o^\star)$ denote the globally best alignment used by $\mathcal{L}_{\mathrm{motif}}$, selected over all valid starts $0 \le s \le W - L$ and both forward and reverse-complement orientations. For the background term, the same aligned motif window was excluded, and all remaining $W - L$ output positions were regularized toward the uniform nucleotide distribution $\mathbf{u} = (0.25, 0.25, 0.25, 0.25)$:

$$\mathcal{L}_{\mathrm{bg}} = \frac{1}{W - L} \sum_{j \notin [s^\star, s^\star + L - 1]} \mathrm{JSD}\left(\widehat{\mathbf{P}}^{(o^\star)}_{j}, \mathbf{u}\right). \tag{6}$$

The motif and background losses were averaged across DBD-positive samples in the minibatch. Non-DBD samples were excluded from both terms.

For the auxiliary classification task, if $y_b \in \{0, 1\}$ is the DBD label and $d_b$ is the unnormalized classifier output, the loss over all $B$ samples was

$$\mathcal{L}_{\mathrm{DBD}} = -\frac{1}{B} \sum_{b=1}^{B} \left[ y_b \log \sigma(d_b) + (1 - y_b) \log(1 - \sigma(d_b)) \right]. \tag{7}$$

The contrastive objective used the normalized 128-dimensional projections $\mathbf{z}_b$ and temperature $\tau = 0.1$. For a DBD-positive anchor $b$, the positive set $\mathcal{P}(b)$ contained every other DBD-positive sample in the same minibatch. All other samples except the anchor itself, including non-DBD samples, occurred in the denominator:

$$\mathcal{L}_{\mathrm{con}} = -\frac{1}{|\mathcal{I}|} \sum_{b \in \mathcal{I}} \frac{1}{|\mathcal{P}(b)|} \sum_{p \in \mathcal{P}(b)} \log \frac{\exp(\mathbf{z}_b^{\mathsf{T}} \mathbf{z}_p / \tau)}{\sum_{k \neq b} \exp(\mathbf{z}_b^{\mathsf{T}} \mathbf{z}_k / \tau)}, \tag{8}$$

**Algorithm 2** Composite Seq2PWM loss for one minibatch

**Input:** predictions $\widehat{\mathbf{P}}$; references $\mathbf{Y}$ and lengths $L$; DBD labels $\mathbf{y}$
**Input:** DBD logits $\mathbf{d}$; normalized projections $\mathbf{z}$; background weight $\lambda_{\text{bg}}$
**Output:** composite loss $\mathcal{L}_{\text{total}}$

$\mathcal{D} \leftarrow \{b : y_b = 1\}$
// PWM losses are defined only for DBD-positive samples
**for all** $b \in \mathcal{D}$ **do**
$\quad \mathcal{W}_b \leftarrow$ every length-$L_b$ window of $\widehat{\mathbf{P}}_b$ in forward and RC orientations
$\quad \ell_{\text{motif}}^{(b)} \leftarrow \min_{W \in \mathcal{W}_b} \text{MeanJSD}(\mathbf{Y}_b, W)$
$\quad (s_b^\star, o_b^\star) \leftarrow$ lowest-JSD alignment
$\quad \mathcal{B}_b \leftarrow \{1, \ldots, 35\} \setminus [s_b^\star, s_b^\star + L_b - 1]$
$\quad \ell_{\text{bg}}^{(b)} \leftarrow |\mathcal{B}_b|^{-1} \sum_{j \in \mathcal{B}_b} \text{JSD}(\widehat{\mathbf{P}}_{b,j}^{(o_b^\star)}, \mathbf{u})$
**end for**
$\mathcal{L}_{\text{motif}} \leftarrow \text{Mean}(\{\ell_{\text{motif}}^{(b)} : b \in \mathcal{D}\})$
$\mathcal{L}_{\text{bg}} \leftarrow \text{Mean}(\{\ell_{\text{bg}}^{(b)} : b \in \mathcal{D}\})$
// Auxiliary losses use the full minibatch
$\mathcal{L}_{\text{DBD}} \leftarrow \text{BinaryCrossEntropyWithLogits}(\mathbf{d}, \mathbf{y})$
$\mathcal{I} \leftarrow \{b : y_b = 1 \text{ and another DBD-positive sample is present}\}$
$\mathcal{L}_{\text{con}} \leftarrow \text{SupervisedContrastive}(\mathbf{z}, \mathbf{y}, \tau = 0.1, \mathcal{I})$
$\mathcal{L}_{\text{total}} \leftarrow \mathcal{L}_{\text{motif}} + \lambda_{\text{bg}}\mathcal{L}_{\text{bg}} + 0.01\mathcal{L}_{\text{DBD}} + 0.1\mathcal{L}_{\text{con}}$
**return** $\mathcal{L}_{\text{total}}$

where $\mathcal{I} = \{b : y_b = 1, |\mathcal{P}(b)| > 0\}$. If a minibatch contained fewer than two DBD-positive samples, $\mathcal{L}_{\text{con}}$ was set to zero. This construction makes DBD-positive samples mutual positives and uses non-DBD samples only as denominator negatives.

The complete objective was

$$\mathcal{L}_{\text{total}} = \mathcal{L}_{\text{motif}} + \lambda_{\text{bg}}\mathcal{L}_{\text{bg}} + 0.01\mathcal{L}_{\text{DBD}} + 0.1\mathcal{L}_{\text{con}}, \tag{9}$$

with $\lambda_{\text{bg}} = 0.1$ during the initial background-loss warm-up and $0.2$ thereafter.

##### Optimization strategy

The model was trained using the AdamW optimizer with a base learning rate of $1 \times 10^{-4}$, weight decay of $1 \times 10^{-2}$, betas of $(0.9, 0.999)$, and epsilon of $1 \times 10^{-8}$. The learning rate was scheduled using the OneCycleLR policy, with a maximum learning rate of $1 \times 10^{-4}$, a warm-up phase covering the first $40\%$ of training steps, an initial division factor of $25.0$, and a final division factor of $100$. Gradient clipping with a maximum norm of $1.0$ was applied to stabilize training. The model was trained with a batch size of 96, and training converged rapidly within approximately 10 epochs. The best-performing checkpoint was saved based on the lowest validation JSD.

Each update zeroed the optimizer gradients, executed the forward pass and composite objective under automatic mixed precision, scaled the loss before backpropagation, unscaled the gradients, clipped the global gradient norm to 1.0, and then applied the AdamW update. The validation metric used for checkpoint selection was the mean motif JSD over DBD-positive validation samples. When a validation protein had multiple annotated motifs, the implementation evaluated every retained motif and accumulated the loss associated with the minimum-JSD reference.

#### Algorithmic summary of motif alignment and JSD evaluation

Seq2PWM outputs a fixed 35-position nucleotide-probability matrix, whereas reference motifs have variable lengths. The evaluation used the following prediction-independent alignment procedure for each predicted matrix $P$ and each available reference motif $Q$ of length $L$:

1. Construct both the forward and reverse-complement orientations of $Q$.
2. Enumerate every contiguous length-$L$ window in the 35-position prediction $P$.
3. Compute the position-averaged Jensen–Shannon divergence (JSD) for each window–orientation combination.
4. Retain the minimum JSD over windows and orientations for that reference motif.
5. If a TF has multiple experimentally annotated reference motifs, repeat steps 1–4 for each reference and report the minimum JSD across the retained references.

Thus, the reported JSD is a best-match motif-recovery metric: it tests whether the prediction recovers at least one annotated specificity after orientation and positional alignment. It should not be interpreted as complete recovery of all distinct binding modes available to a TF. The same alignment procedure was applied to Seq2PWM and all baseline predictions unless otherwise stated.

#### Localization of the predicted motif within the fixed output window

Although the reference motif is used for alignment during training and benchmark evaluation, Seq2PWM does not require a reference motif at inference time. The background/non-motif regularization penalizes informative nucleotide preferences outside the aligned motif region and encourages these positions toward the uniform nucleotide distribution. Consequently, the 35-position output typically contains a localized high-information region surrounded by low-information background, allowing the approximate location of the predicted motif to be identified directly from the output matrix, for example using positional information content or entropy. However, the model does not explicitly predict motif start and end coordinates, and the precise motif boundaries can remain ambiguous, particularly when information content decays gradually at the motif edges.

#### Ablation analyses

Architectural, input-data, and objective-function ablations were evaluated on the homology-controlled DeepPBS benchmark (Figs. S9 and S10). Benchmark proteins and all members of their MMseqs2 clusters at the 70% sequence-identity threshold were excluded from training. The train/validation/test files, random seed, minibatch size, number of epochs, optimizer and scheduler settings, loss weights, checkpoint-selection rule, and evaluation code were shared unless the quantity being ablated required a specific change. Each variant was trained as an independent model rather than being evaluated by masking a component only at inference time. All reported ablation values were obtained with the common random seed 42.

##### Architectural and input-data ablations

The structural ablations were implemented as explicit alternative forward paths in the same model class. Unrelated modules and their dimensionalities were retained so that each comparison isolated one source of information or one transformation as closely as possible.

**Without ESM-2 representations.** In the complete model, each residue is represented by a 1,280-dimensional pretrained ESM-2 embedding. In the *w/o ESM* variant, the ESM cache was not loaded and integer amino-acid identifiers were instead mapped through a trainable embedding table with 21 entries and the same 1,280-dimensional output size. Padding positions were removed by the protein mask after embedding. Chain-identity embeddings, the width-5 convolutional encoder, batch normalization and ReLU activation, learned PWM-position queries, multi-head cross-attention, the PWM prediction head, the DBD-classification head, and the contrastive projection head were unchanged. This comparison therefore tests the contribution of pretrained protein-language-model information while preserving the capacity and interface of the downstream network.

**Without the local convolutional encoder.** The complete model concatenates the residue representation with an 8-dimensional chain-identity embedding and applies a one-dimensional convolution with kernel width 5, symmetric padding, and 512 output channels. In the *w/o CNN* variant, this convolution was replaced by a linear map from the concatenated feature at each residue to 512 dimensions. Because this map is applied independently at every sequence position, it cannot exchange information between neighboring residues. Batch normalization, ReLU activation, padding-mask application, learned PWM-position queries, cross-attention, and all prediction and auxiliary heads were retained. The comparison isolates the benefit of short-range residue-context mixing from the effects of feature dimensionality and downstream attention.

**Without protein–PWM cross-attention.** The *w/o cross-attention* variant retained the ESM-2 residue representations and local convolutional encoder but removed the interaction between the 35 learned PWM-position queries and the protein features. Valid residue features were aggregated by uniform masked mean pooling, giving each non-padding residue weight $1/n_b$ for a protein containing $n_b$ valid residues. A single linear layer then mapped the resulting 512-dimensional protein vector to $35 \times 4$ logits, which were reshaped to a 35-position matrix and normalized across the four nucleotide channels with softmax. The same pooled vector was supplied to the DBD-classification and contrastive heads. Consequently, this variant can generate a protein-specific PWM but cannot learn a different protein-residue weighting for each PWM position; its reported residue-importance values are uniform pooling weights rather than learned attention weights.

**Without sequence augmentation.** Sequence augmentation was a data-level operation rather than a change to the network. In the complete setting, annotated DBD sequences were randomly extended with native flanking residues during construction of training examples. For validation and test sets, each source protein was represented by a single DBD-containing sequence with a predefined 20-aa native-flanking extension, rather than multiple randomly extended variants, to avoid redundant evaluation samples while retaining limited native sequence context. Validation and test inputs were not randomly augmented. This comparison tests whether exposure to alternative DBD boundaries and surrounding sequence context improves generalization.

##### Objective-function ablations

Loss ablations used the complete architecture and the same training data. The training implementation forms the total objective by adding a component only when its configured weight is positive; a loss ablation was therefore produced by setting the selected coefficient to zero throughout training while leaving the remaining coefficients unchanged. The full objective contained motif-reconstruction JSD, background/non-motif JSD regularization, DBD-classification BCE, and the supervised contrastive term described above.

**Without background regularization.** For the *w/o background loss* model, $\lambda_{\text{bg}}$ was fixed to zero, including during the initial background-loss warm-up. Motif alignment and the motif-region JSD loss were retained, as were both auxiliary losses. This model was therefore supervised to reproduce an annotated motif somewhere in the 35-position output but received no direct penalty encouraging the remaining positions to approach the uniform nucleotide distribution. Its effect was assessed separately inside and outside the best-aligned motif window.

**Without DBD-classification loss.** For the *w/o DBD-classification loss* model, the coefficient of $\mathcal{L}_{\text{DBD}}$ was set to zero. Motif and background losses continued to use DBD-positive samples, and the contrastive term continued to use DBD status to define positive anchors and denominator negatives. Thus, DBD labels remained available to the contrastive objective, but neither the shared protein representation nor the DBD-classification head received direct BCE supervision. This distinction is important when interpreting the marked decrease in held-out DBD/non-DBD AUROC, AUPRC, and MCC in Fig. S10C.

**Without contrastive loss.** For the *w/o contrastive loss* model, the coefficient of $\mathcal{L}_{\text{con}}$ was set to zero while motif JSD, background regularization, and DBD-classification BCE were retained. The 128-dimensional normalized projection head therefore supplied no contrastive training signal, whereas the classifier still explicitly separated DBD-positive and non-DBD sequences. This comparison tests whether minibatch-level organization of DBD representations provides information beyond the binary auxiliary classification task.

##### Model selection and paired evaluation

For every ablation, the checkpoint with the lowest mean validation motif JSD over DBD-positive proteins was selected. Test PWM accuracy was then computed using the same exhaustive sliding-window and forward/reverse-complement alignment used for the complete model. For proteins with multiple retained reference motifs, the minimum JSD over references was reported. Because every model was evaluated on the same benchmark proteins, ablation effects were also summarized as paired per-protein differences, $\Delta\text{JSD} = \text{JSD}_{\text{ablation}} - \text{JSD}_{\text{full}}$; positive values indicate that removal of the component increased prediction error. In addition to motif-region JSD, the loss ablations were evaluated using non-motif-region JSD and, where relevant, DBD/non-DBD classification metrics. These controls distinguish a change in motif reconstruction from loss-specific effects on background calibration or DBD discrimination.

#### Species divergence-time analysis

To complement the protein-sequence-distance analysis, we quantified the evolutionary separation between each candidate species and *Homo sapiens* using species divergence time. Scientific species names associated with the retained candidate homologues were mapped to TimeTree taxa. For each successfully resolved species, the divergence time from *Homo sapiens* was obtained from TimeTree and reported in millions of years ago (Ma). Candidates whose species could not be unambiguously resolved or for which no valid divergence-time estimate was available were excluded from this analysis. Species divergence time corresponds to the estimated age of the most recent common ancestor (MRCA) shared by the candidate species and *Homo sapiens*. Species divergence time was therefore treated as a species-level evolutionary variable rather than as a TF-specific sequence distance.

**A**

| | Data Sources | Number of TF | Unique TF counts |
|---|---|---|---|
| **Positive Samples (DBD-containing)** | JASPAR (2026) | 2428 | 2680 |
| | HOCOMOCO (v14) | 1107 | |
| **Negative Samples (Non-binding)** | TF non-DBD | 1000 | 2000 |
| | Non-TF | 1000 | |

**B**

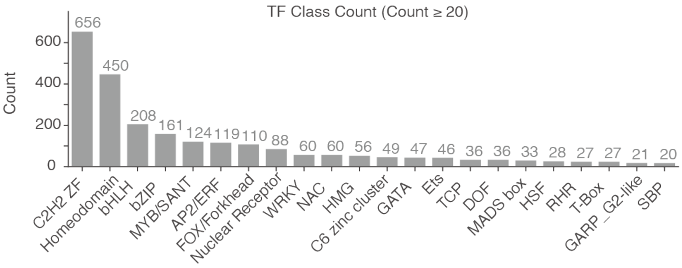

**C**

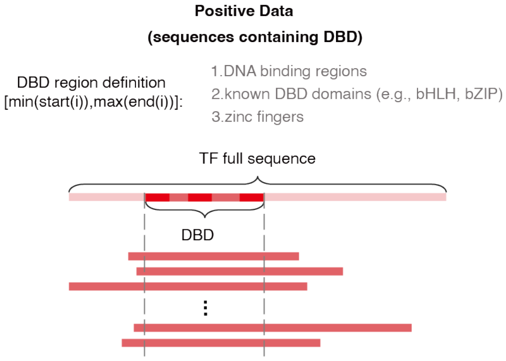

**D**

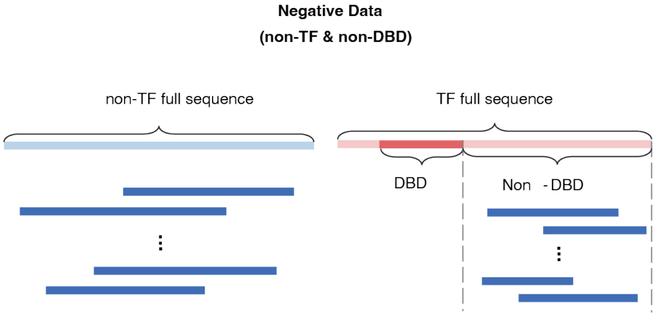

**E**

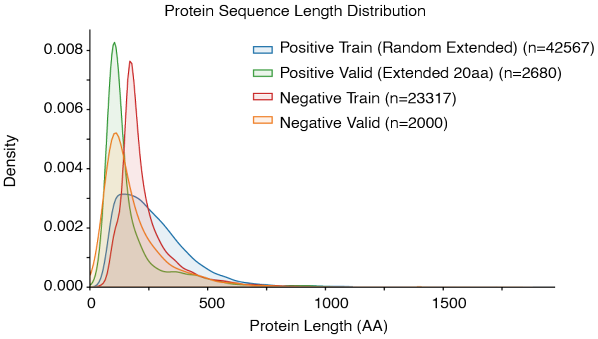

**F**

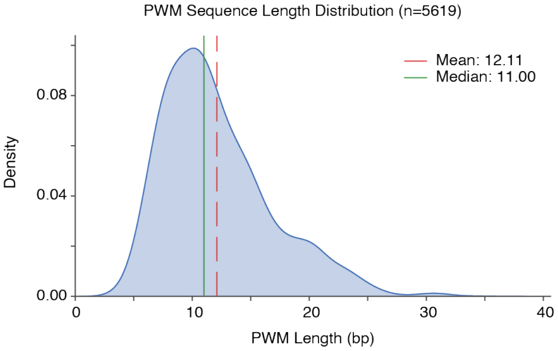

**Fig. S1. Dataset curation and characteristics of the monomer training and evaluation data.** **A,** Summary of positive and negative sequence datasets. After filtering for valid annotated DNA-binding domains (DBDs) of 20–1,000 amino acids, the final positive dataset contained 5,619 TF–PWM pairs representing 2,680 unique TFs. Negative source sequences comprised 1,000 non-DBD regions sampled from TF proteins and 1,000 sequences sampled from non-TF proteins without DNA-binding annotations. **B,** Numbers of TFs in DBD families represented by at least 20 TFs. **C,** Definition of the positive DBD interval and positive-sample augmentation. The DBD interval spans the minimum start coordinate to the maximum end coordinate of all DNA-binding-related annotations. Training variants were generated by extending this interval with randomly selected native flanking residues. **D,** Construction of the two negative-sequence classes: segments sampled outside annotated DBDs in TF proteins and segments sampled from non-TF proteins lacking DNA-binding-related annotations. **E,** Sequence-length distributions for the positive and negative training and validation datasets. Counts in parentheses denote augmented training samples; validation sets contain one sequence per source protein. **F,** Length distribution of the 5,619 curated PWMs. The mean PWM length was 12.11 bp and the median was 11.00 bp; no retained motif exceeded 35 bp.

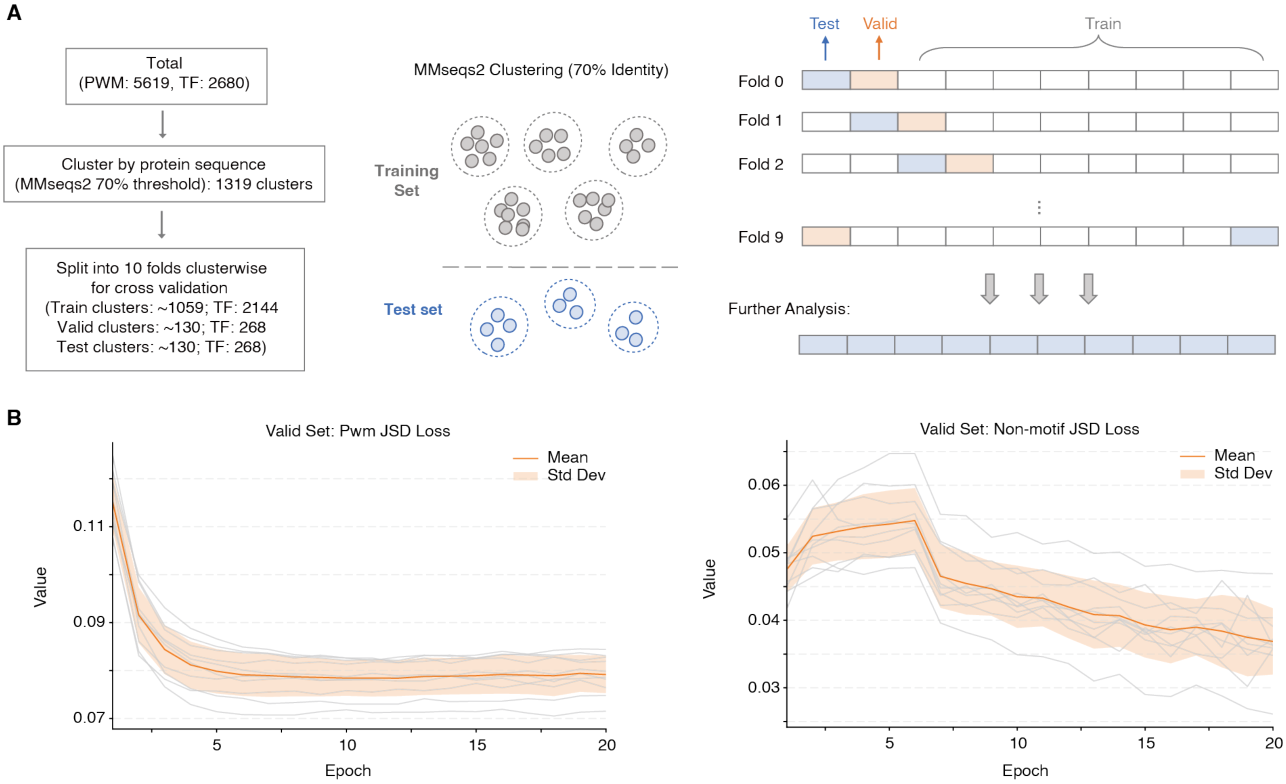

**Fig. S2. Clusterwise 10-fold cross-validation and model-training dynamics.** **A,** Cross-validation workflow. The 2,680 retained TFs and 5,619 TF–PWM pairs were grouped into 1,319 non-overlapping MMseqs2 clusters using a 70% sequence-identity threshold and 0.8 coverage threshold. Clusters, rather than individual TFs, were assigned to 10 folds so that members of the same MMseqs2 cluster could not occur in different partitions. In round $i$, fold $i$ was held out for testing, fold $(i+1) \bmod 10$ was used for validation and checkpoint selection, and the remaining eight folds were used for training. Predictions from all held-out folds were aggregated for the final evaluation. **B,** Validation-loss trajectories across the 10 cross-validation rounds. Left, Jensen–Shannon divergence (JSD) loss for PWM reconstruction. Right, Non-motif JSD loss, which encourages nucleotide probabilities outside the aligned motif window to approach the uniform distribution. Gray curves show individual folds, the orange curve shows the across-fold mean, and shading indicates the standard deviation.

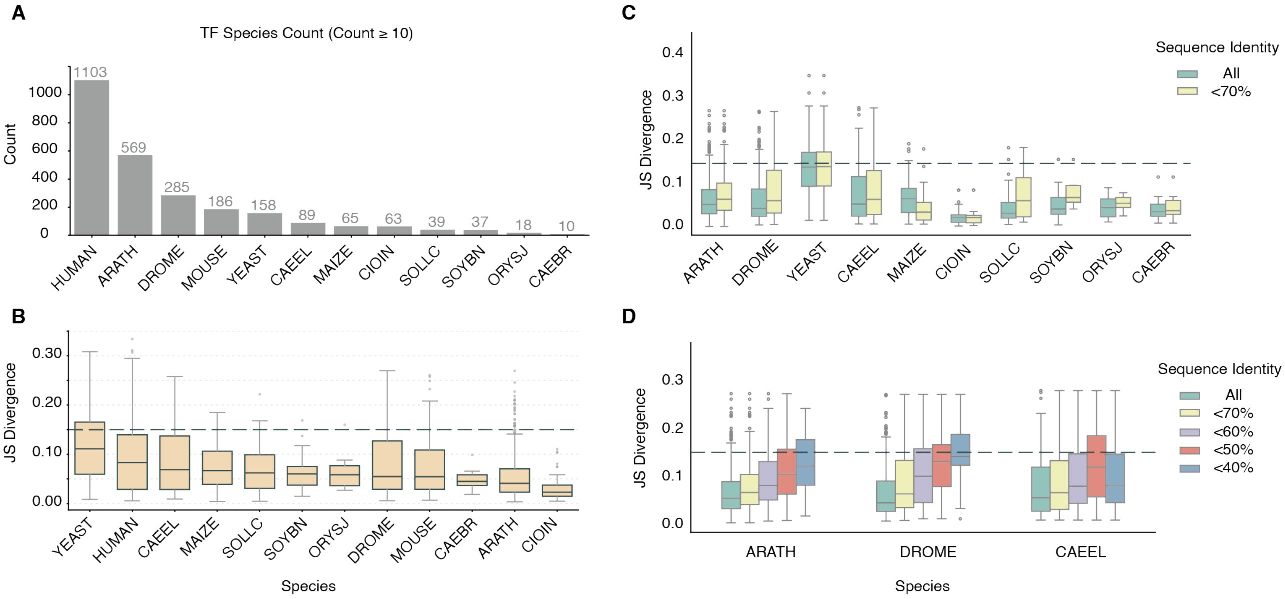

**Fig. S3. Cross-species generalization and zero-shot motif prediction performance of Seq2PWM.** **A,** Species distribution of transcription factors (TFs) in the curated dataset. Only species represented by $\geq 10$ TFs are shown. **B,** Species-specific Jensen–Shannon divergence (JSD) distributions aggregated across the test sets from 10-fold cross-validation. Box plots are ordered from left to right by decreasing median JSD. **C,** Zero-shot evaluation using a leave-one-species-out (LOSO) framework. For each target species, the model was trained on a dataset from which all TFs belonging to that species were strictly withheld. Box plots compare the JSD distributions of all held-out TFs (green) with those of a homology-filtered subset (yellow; $< 70\%$ sequence identity to the multi-species training set). This filtering was applied to minimize implicit data leakage caused by conserved cross-species homologues. **D,** Multi-tiered homology filtering for three highly represented model organisms: *Arabidopsis thaliana*, *Drosophila melanogaster*, and *Caenorhabditis elegans*. Performance of the LOSO models was evaluated using progressively more restrictive sequence-identity thresholds (all sequences, $< 70\%$, $< 60\%$, $< 50\%$, and $< 40\%$), providing increasingly stringent tests as similarity to the training set decreases.

**A**

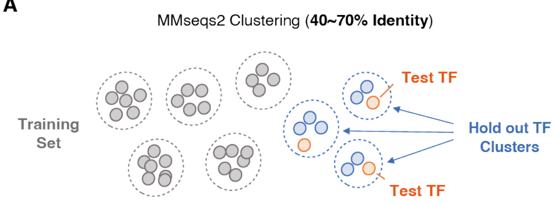

**B**

| **Cluster threshold** | Total TFs | Number of Clusters | Hold out Clusters | Hold out TFs | Training TFs |
|---|---|---|---|---|---|
| **70%** | 2680 | 1319 | 31 | 135 | 2545 |
| **60%** | | 959 | 32 | 192 | 2488 |
| **50%** | | 655 | 27 | 325 | 2355 |
| **40%** | | 456 | 28 | 444 | 2236 |

**C**

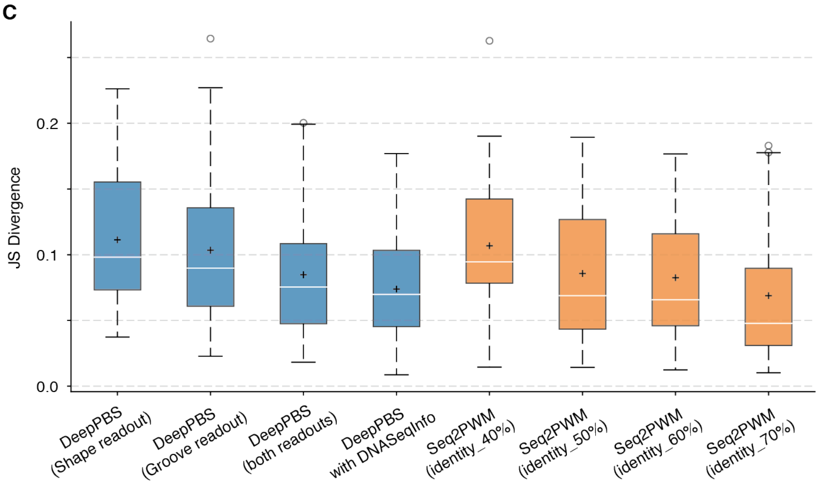

**D**

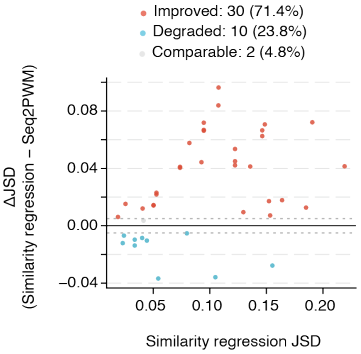

**Fig. S4. Benchmark performance under varying homology-filtering thresholds and matched comparison with similarity regression.** **A,** Cluster-level hold-out strategy used to reduce sequence-homology overlap between the Seq2PWM training set and the DeepPBS benchmark. TF DBD sequences were clustered using MMseqs2 at sequence-identity thresholds ranging from 40% to 70%, and any cluster containing a benchmark TF was excluded from model training at the corresponding threshold. **B,** Dataset statistics under the four homology-filtering thresholds. The table summarizes the total number of TFs, the number of MMseqs2 clusters, the numbers of benchmark-containing clusters and TFs excluded from training, and the number of TFs retained for model training at each sequence-identity cutoff. **C,** Comparison of PWM-prediction JSD distributions for DeepPBS and Seq2PWM. Blue box plots show four DeepPBS variants based on shape readout, groove readout, combined shape-and-groove readouts, or combined readouts with additional DNA-sequence information. Orange box plots show Seq2PWM models trained after excluding benchmark-containing clusters at sequence-identity thresholds of 40%, 50%, 60%, and 70%. Lower JSD indicates closer agreement with the experimental motif. **D,** Matched comparison between similarity regression (SR) and Seq2PWM for the 42 benchmark proteins supported by the published family-specific SR models. For each protein, the SR JSD is plotted against the paired difference $\Delta\text{JSD} = \text{JSD}_{\text{SR}} - \text{JSD}_{\text{Seq2PWM}}$. Positive values indicate lower prediction error for Seq2PWM, negative values indicate lower error for SR, and values near zero indicate comparable performance. Seq2PWM achieved lower JSD for 30 of 42 proteins (71.4%), higher JSD for 10 proteins (23.8%), and comparable performance for 2 proteins (4.8%). Predictions with $\Delta\text{JSD} \geq 5 \times 10^{-3}$ were classified as improved, those with $\Delta\text{JSD} \leq -5 \times 10^{-3}$ as degraded, and the remaining predictions as comparable.

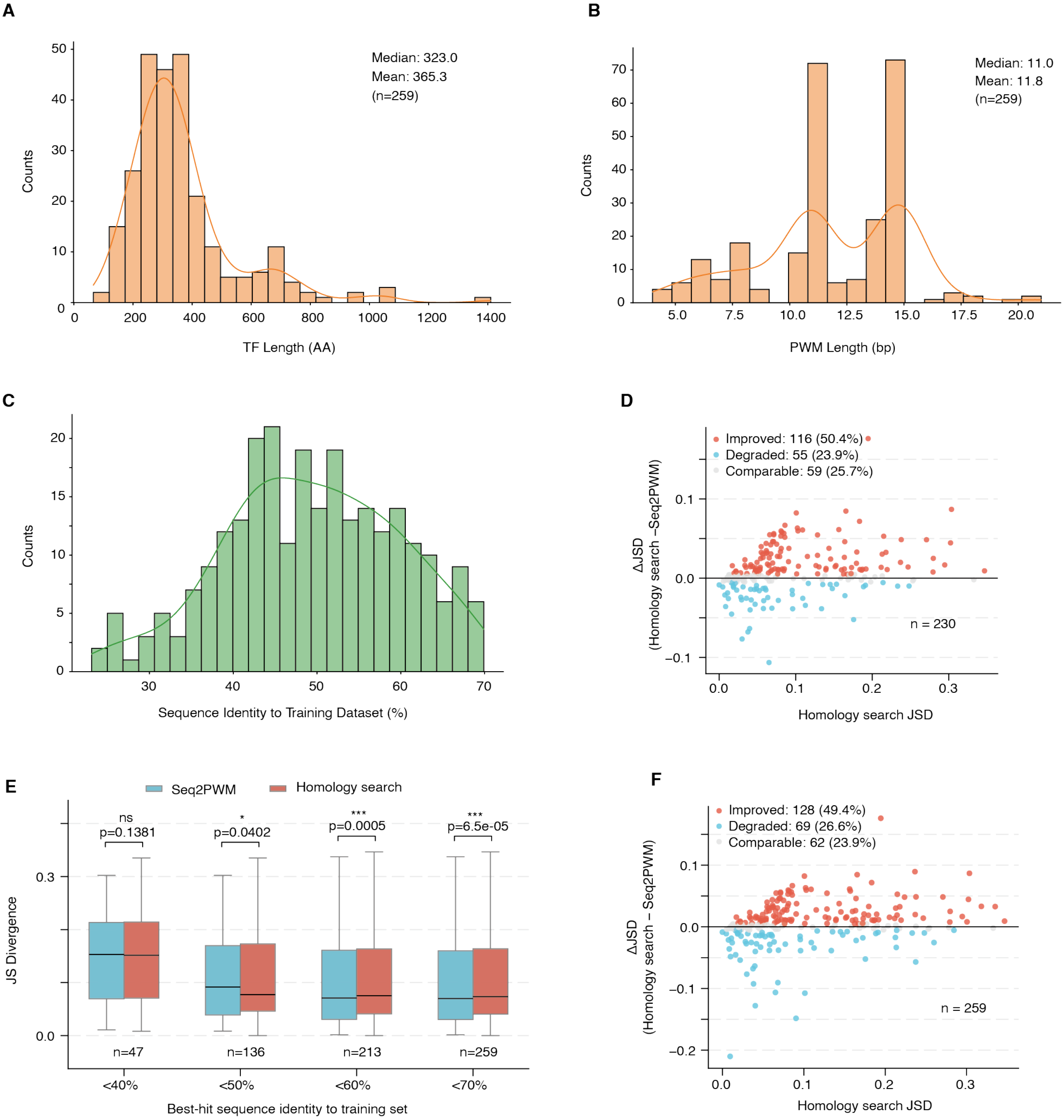

**Fig. S5. Performance of Seq2PWM on an independent plant transcription factor dataset.** **A,** Distribution of protein sequence lengths for the evaluated plant TFs (median: 323.0 AA). **B,** Length distribution of the corresponding experimental position weight matrices (PWMs) (median: 11.0 bp). **C,** Distribution of the sequence identity between the test set TFs and the training dataset. All test sequences were retained by the $< 70\%$ full-length identity filtering procedure against the training resource (median reported identity: 49.1%). **D,** Descriptive paired-difference plot for the 230 TFs classified by Seq2PWM as DBD-positive. Positive $\Delta$JSD values indicate lower error for Seq2PWM than for the homology-based null model. **E,** Comparison of Seq2PWM with the homology-based null model on the complete independent EEADannot test set (259 TFs). The analysis includes all annotated DBD sequences, regardless of the DBD/non-DBD class predicted by Seq2PWM, and is stratified according to the best-hit sequence identity, where the best hit is defined as the training-set match with the minimum E-value. Statistical significance between Seq2PWM and the null model within each sequence-identity threshold was assessed using a one-sided paired Wilcoxon signed-rank test, with the alternative hypothesis that Seq2PWM produces lower JSD values than the null model. ns, not significant; $^{*}P < 0.05$; $^{***}P < 0.001$. **F,** Descriptive paired-difference plot for the complete 259-TF test set. Positive $\Delta$JSD values indicate lower error for Seq2PWM than for the homology-based null model. Predictions with $\Delta\text{JSD} \geq 5 \times 10^{-3}$ were classified as improved, those with $\Delta\text{JSD} \leq -5 \times 10^{-3}$ as degraded, and the remaining predictions as comparable.

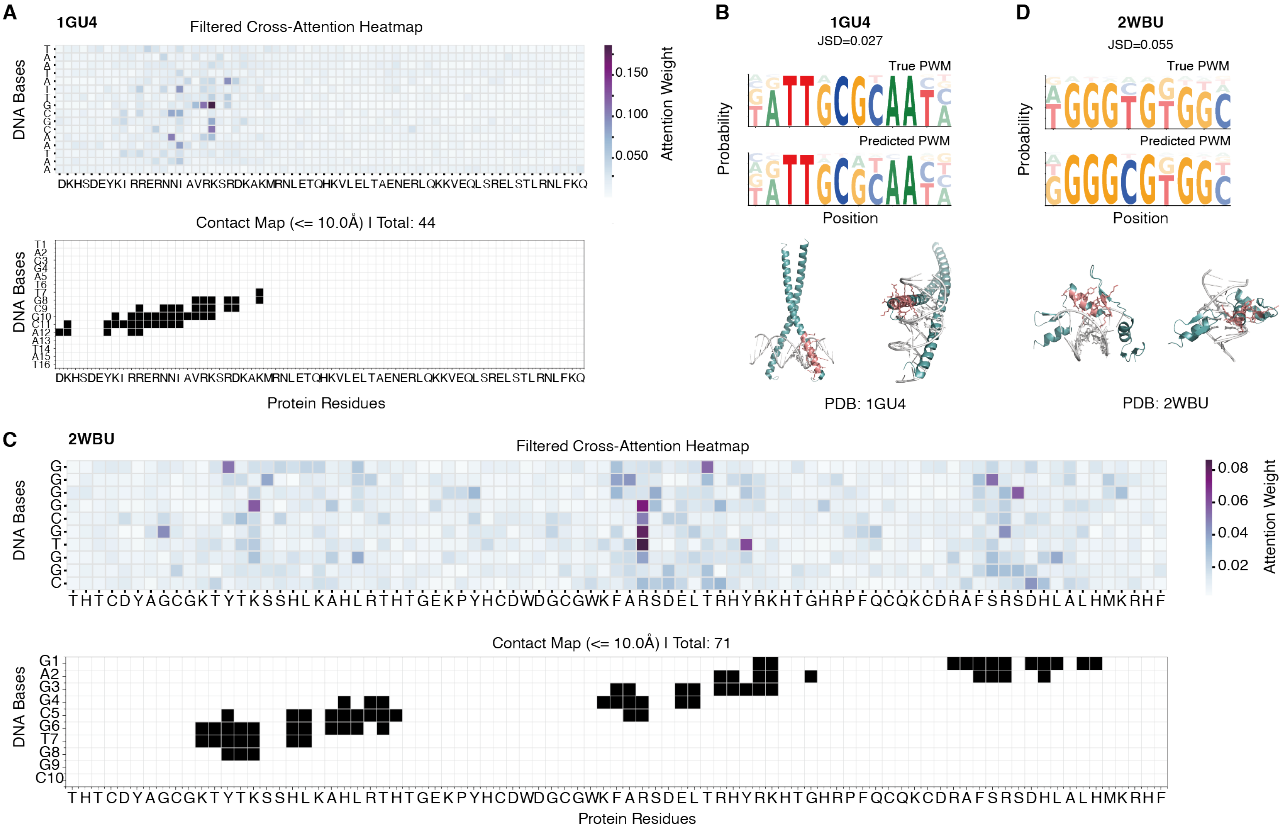

**Fig. S6. Position-resolved cross-attention and protein–DNA contact examples.** **A,C,** Alignment between the model’s filtered cross-attention heatmaps (top) and the empirical PDB contact maps at a $\leq 10.0$ Å threshold (bottom) for benchmark complexes 1GU4 (A) and 2WBU (C). **B,D,** Highly accurate PWM predictions corresponding to 1GU4 (B) and 2WBU (D) compared with the true motifs, alongside their 3D structural representations illustrating the interacting side chains at the protein-DNA interface.

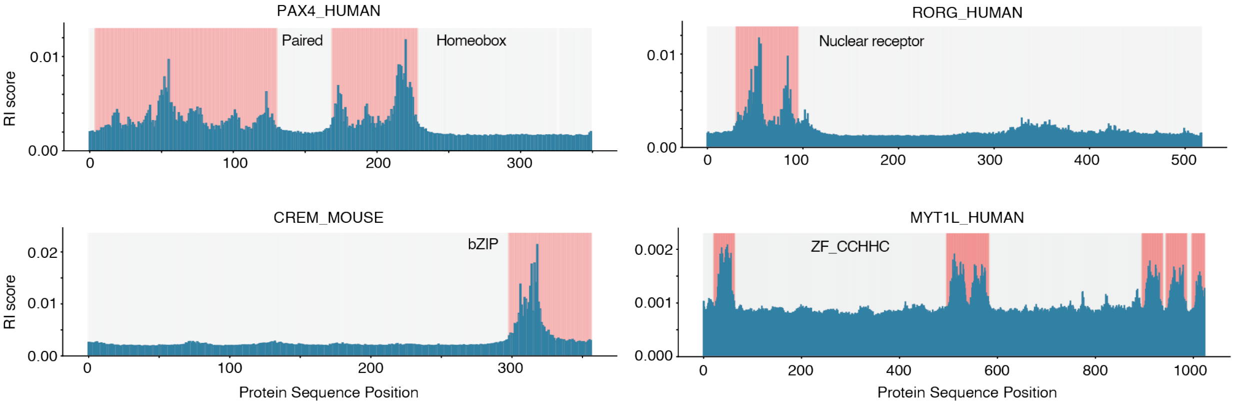

**Fig. S7. Residue-importance profiles across representative full-length TF sequences.** Distribution of model-derived residue weights across four structural families (Homeobox, Nuclear receptor, bZIP, and ZF_CCHHC). Annotated DNA-binding domain (DBD) regions are highlighted with a red background, illustrating the relationship between high-weight regions and annotated DBD locations in these examples.

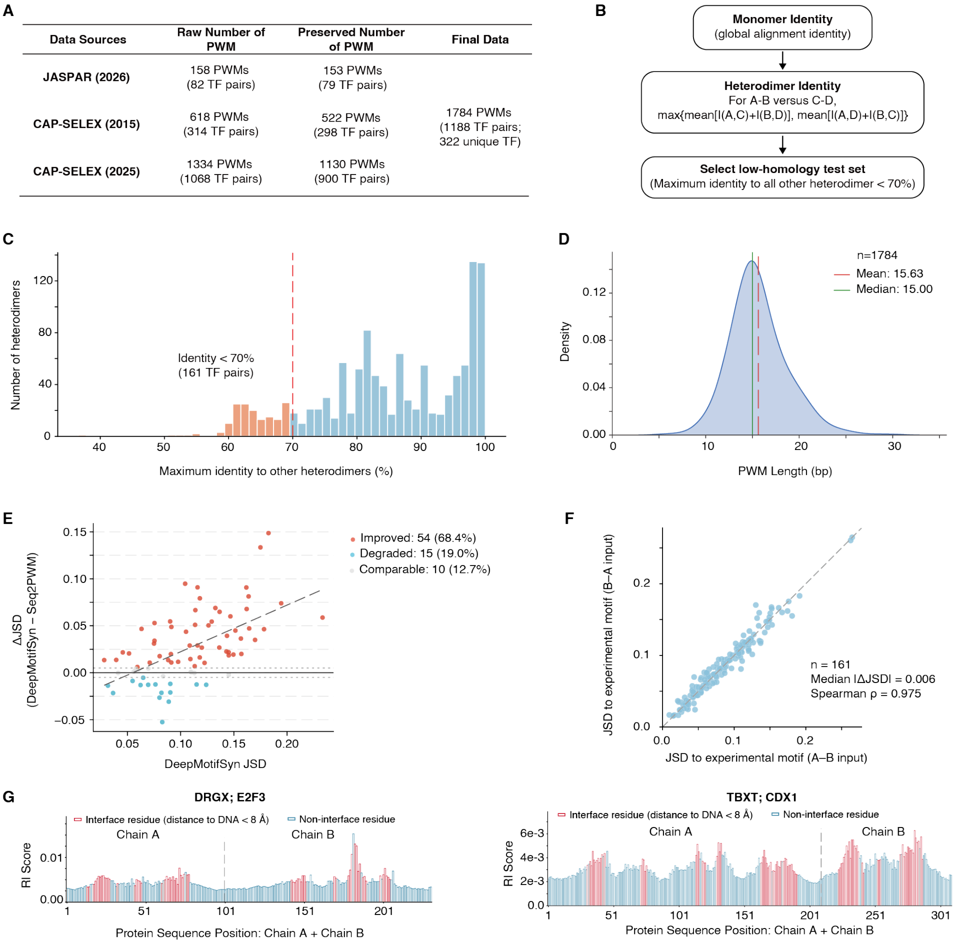

**A**

| Data Sources | Raw Number of PWM | Preserved Number of PWM | Final Data |
| --- | --- | --- | --- |
| **JASPAR (2026)** | 158 PWMs (82 TF pairs) | 153 PWMs (79 TF pairs) | |
| **CAP-SELEX (2015)** | 618 PWMs (314 TF pairs) | 522 PWMs (298 TF pairs) | 1784 PWMs (1188 TF pairs; 322 unique TF) |
| **CAP-SELEX (2025)** | 1334 PWMs (1068 TF pairs) | 1130 PWMs (900 TF pairs) | |

**Fig. S8. Curation, low-homology test-set construction, baseline comparison, and input-order consistency for heterodimeric transcription factors.** **A,** Summary of heterodimer PWM data collected from JASPAR 2026, CAP-SELEX 2015, and CAP-SELEX 2025. After gap-length filtering, identifier harmonization, quality control, cross-source integration, and removal of redundant entries, the final dataset contained 1,784 heterodimer PWMs representing 1,188 unique TF pairs composed of 322 unique TFs. **B,** Workflow for constructing the low-homology heterodimer test set. Pairwise identities between monomer DBD sequences were calculated using global sequence alignment. For heterodimers A–B and C–D, heterodimer-level identity was defined as the larger mean identity across the two possible chain assignments, $\text{mean}[I(A, C) + I(B, D)]$ and $\text{mean}[I(A, D) + I(B, C)]$. Heterodimers whose maximum identity to every other heterodimer in the dataset was below 70% were selected as the low-homology test set. **C,** Distribution of the maximum heterodimer identity to all other heterodimers in the dataset. The dashed line indicates the 70% sequence-identity threshold. The 161 TF pairs below this threshold were assigned to the low-homology test set, whereas the remaining heterodimer pairs were retained for training. **D,** Length distribution of the 1,784 retained heterodimer PWMs. The dashed and solid vertical lines indicate the mean motif length (15.63 bp) and median motif length (15 bp), respectively; no retained motif exceeded 35 bp. **E,** Matched comparison between DeepMotifSyn and Seq2PWM for the 79 low-homology test pairs supported by the released DeepMotifSyn model. For each pair, the DeepMotifSyn JSD is plotted against the paired difference $\Delta\text{JSD} = \text{JSD}_{\text{DeepMotifSyn}} - \text{JSD}_{\text{Seq2PWM}}$. Positive values indicate lower prediction error for Seq2PWM, negative values indicate lower error for DeepMotifSyn, and values near zero indicate comparable performance. Seq2PWM achieved lower JSD for 54 of 79 pairs (68.4%), higher JSD for 15 pairs (19.0%), and comparable performance for 10 pairs (12.7%). **F,** Input-order consistency of Seq2PWM heterodimer predictions. Each of the 161 low-homology test pairs was evaluated in both A–B and B–A input orders. The x- and y-axes show the JSD between the predicted and experimental heterodimer motifs for the two respective input orders, and the dashed line indicates $y = x$. Prediction errors were highly consistent between the two orderings (Spearman $\rho = 0.975$), with a median absolute paired difference of 0.006 JSD, indicating that reversing the arbitrary order of the two TF inputs had only a minor effect on composite-motif prediction accuracy. **G,** Model-derived residue-importance (RI) scores for the representative DRGX–E2F3 and TBXT–CDX1 heterodimers across the concatenated protein chains. Residues within 8 Å of DNA in the corresponding AlphaFold 3 structural models are highlighted as interface residues. High RI scores overlap portions of the predicted protein–DNA interfaces; these structural models are shown illustratively and are not treated as independent validation of nucleotide specificity.

**A**

| Variant | Pretrained ESM | Local CNN | Cross-attention | PWM prediction head | Data augmentation |
| --- | --- | --- | --- | --- | --- |
| **Full model** | √ | √ | √ | Position-wise MLP | √ |
| **w/o ESM** | × (Trainable AA embedding) | √ | √ | Position-wise MLP | √ |
| **w/o CNN** | √ | × (Residue-wise linear) | √ | Position-wise MLP | √ |
| **w/o cross-attention** | √ | √ | × (mean pooling) | Global linear head | √ |
| **w/o data augmentation** | √ | √ | √ | Position-wise MLP | × |

**B**

| Variant | λ(PWM) | λ(bg) | λ(DBD) | λ(contra) |
| --- | --- | --- | --- | --- |
| **Full loss** | 1.0 | 0.1-0.2 | 0.01 | 0.1 |
| **w/o bg jsd loss** | 1.0 | 0 | 0.01 | 0.1 |
| **w/o DBD BCE loss** | 1.0 | 0.1-0.2 | 0 | 0.1 |
| **w/o contrastive loss** | 1.0 | 0.1-0.2 | 0.01 | 0 |

**C**

| Variant | Mean JSD ± SD ↓ | Median JSD [Q1, Q3] ↓ | Δ Mean JSD vs Full |
| --- | --- | --- | --- |
| **Full model** | **0.069 ± 0.049** | **0.048 [0.031, 0.090]** | **0** |
| **w/o ESM** | 0.114 ± 0.047 | 0.103 [0.079, 0.152] | +0.045 |
| **w/o CNN** | 0.079 ± 0.052 | 0.058 [0.042, 0.129] | +0.010 |
| **w/o cross-attention** | 0.080 ± 0.051 | 0.060 [0.039, 0.125] | +0.011 |
| **w/o data augmentation** | 0.080 ± 0.052 | 0.055 [0.042, 0.114] | +0.011 |

**D**

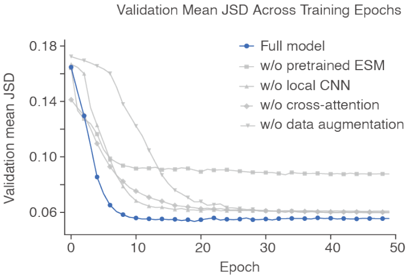

**E**

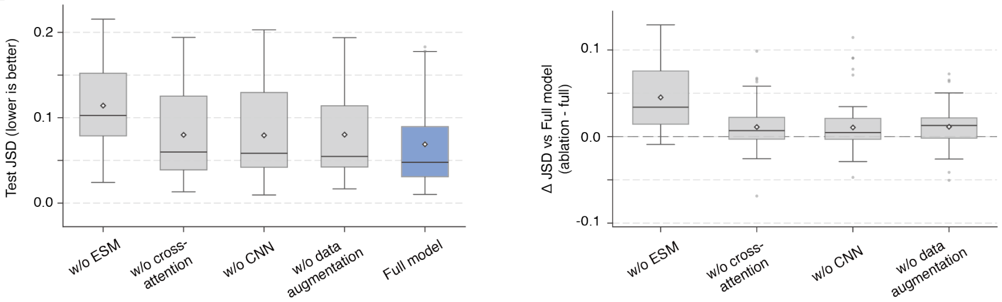

**Fig. S9. Ablation analysis of the Seq2PWM architecture.** All ablation models were evaluated on the DeepPBS benchmark after excluding from training all MMseqs2 clusters containing benchmark proteins at the 70% sequence-identity threshold. **A,** Architectural configurations of the full Seq2PWM model and four ablated variants. In the *w/o ESM* variant, pretrained ESM-2 representations were replaced with trainable amino-acid embeddings. In the *w/o CNN* variant, the local convolutional encoder was replaced with a residue-wise linear projection. In the *w/o cross-attention* variant, protein features were aggregated by mean pooling and passed to a global linear PWM-prediction head. The data-augmentation ablation was trained without random extension of the annotated DBDs using native flanking sequences. **B,** Loss weights used for the complete training objective and the three loss-ablation variants. The full objective combines the motif PWM JSD loss, background or non-motif JSD regularization, auxiliary DBD-classification BCE loss, and contrastive loss. The background-loss weight was set to 0.1 during the first five epochs and increased to 0.2 thereafter. **C,** Summary of PWM-prediction performance for the architectural ablations. Mean JSD, median JSD with the first and third quartiles, and the change in mean JSD relative to the full model are shown. Lower JSD indicates greater agreement between the predicted and experimentally determined PWMs. **D,** Validation mean JSD across training epochs for the full model and architectural ablations. The full model converged rapidly and achieved the lowest validation error, whereas removal of the pretrained ESM-2 representations produced the largest performance reduction. **E,** Left, distributions of test-set JSD for the full model and architectural ablations. Right, paired differences in test-set JSD between each architectural ablation and the full model. $\Delta$JSD is defined as $\text{JSD}_{\text{ablation}} - \text{JSD}_{\text{full}}$; positive values therefore indicate reduced performance relative to the full model.

**A**

| Variant | Motif Mean JSD ↓ | Δ Mean JSD vs Full | Motif Median JSD [Q1, Q3] ↓ | Non-Motif Mean JSD ↓ | AUROC ↑ | AUPRC ↑ | MCC ↑ |
|---|---|---|---|---|---|---|---|
| **Full loss** | **0.0698** | **0** | **0.0485 [0.0323, 0.0913]** | **0.0279** | **0.9437** | **0.9515** | **0.6626** |
| **w/o non-motif loss** | 0.0805 | 0.0108 | 0.0656 [0.0416, 0.1034] | 0.0868 | 0.9291 | 0.9422 | 0.6544 |
| **w/o DBD BCE loss** | 0.0755 | 0.0057 | 0.0559 [0.0398, 0.1073] | 0.0395 | 0.6726 | 0.7482 | 0.2415 |
| **w/o contrastive loss** | 0.0782 | 0.0084 | 0.0550 [0.0420, 0.1264] | 0.0424 | 0.9257 | 0.9358 | 0.6604 |

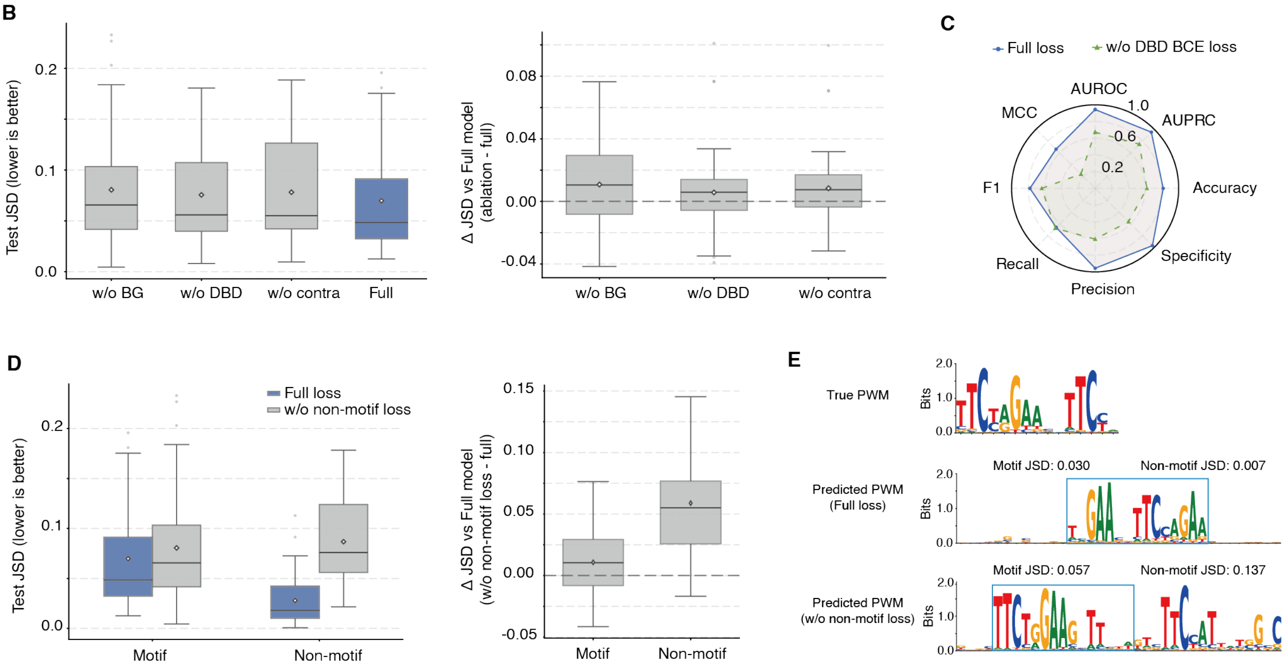

**Fig. S10. Ablation analysis of the Seq2PWM training objectives.** **A,** Summary of the loss-function ablations. Motif-region mean and median JSD, non-motif-region mean JSD, and DBD-classification performance measured by area under the receiver operating characteristic curve (AUROC), area under the precision–recall curve (AUPRC), and Matthews correlation coefficient (MCC) are reported. **B,** Left, distributions of motif-region test JSD for the full objective and models trained without background JSD regularization, DBD-classification BCE loss, or contrastive loss. Right, paired changes in motif-region JSD for each loss ablation relative to the full objective, calculated as $\mathrm{JSD}_{\mathrm{ablation}} - \mathrm{JSD}_{\mathrm{full}}$. **C,** Comparison of DBD/non-DBD classification metrics between the full objective and the model trained without the DBD-classification BCE loss. Removing this auxiliary objective substantially reduced DBD-discrimination performance. **D,** Left, motif- and non-motif-region JSD distributions for models trained with the full objective or without the background/non-motif JSD loss. Right, paired JSD differences between the model without the non-motif loss and the full model, shown separately for motif and non-motif positions. The increase in non-motif JSD demonstrates that background regularization primarily constrains nucleotide probabilities outside the aligned motif region. **E,** Representative experimental PWM and predictions generated using the full objective or without the non-motif loss. The corresponding motif- and non-motif-region JSD values are indicated.

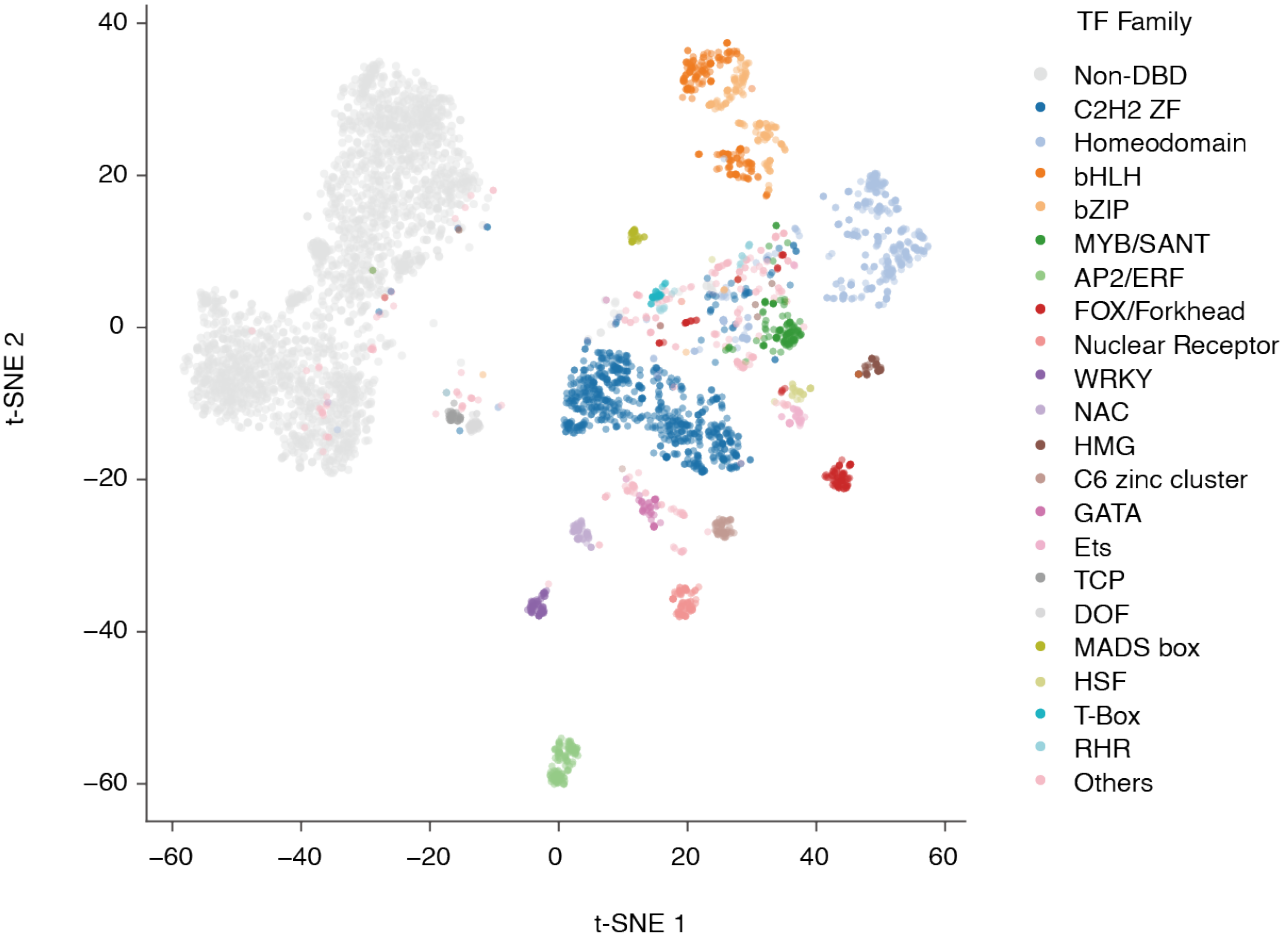

**Fig. S11. Latent representation of TF families and negative sequences.** t-SNE visualization of the model’s latent feature space using data from the 10-fold cross-validation, including 2,000 negative non-TF/non-DBD samples. The visualization is descriptive and is not used as an independent quantitative test of family separation.

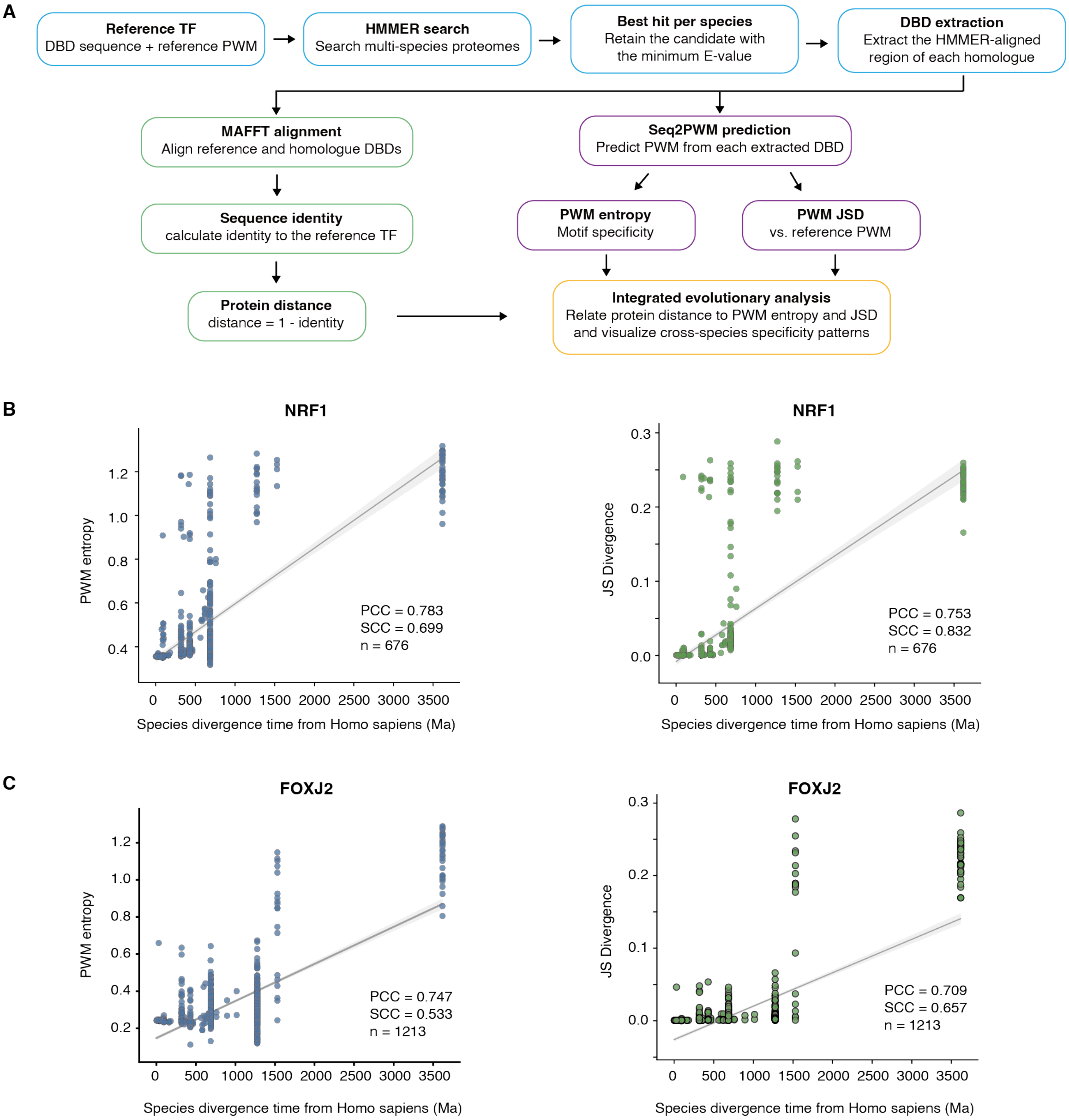

**Fig. S12. Comparative analysis of predicted TF specificity across candidate homologues and species divergence time.** **A,** Workflow for comparative analysis of predicted TF specificity across candidate homologues. For each reference TF, the annotated DBD sequence and reference motif define the query. HMMER is used to search multi-species proteomes and retain a candidate hit per species; the aligned candidate DBD region is extracted and supplied to Seq2PWM. Candidate and reference DBDs are aligned with MAFFT to estimate protein-sequence distance. Predicted motifs are summarized by minimum-window entropy and by JSD to the reference motif, and these quantities are integrated with the species-level comparison shown in Fig. 4. **B,C,** Species-level evolutionary analysis for NRF1 (**B**) and FOXJ2 (**C**). Predicted motif entropy (left) and JSD from the corresponding human reference motif (right) are plotted against the divergence time between each candidate species and *Homo sapiens*, expressed in millions of years ago (Ma). Pearson correlation coefficient (PCC) and Spearman correlation coefficient (SCC) are shown for each comparison. $n$ denotes the number of candidate homologues with valid species-divergence-time estimates.
